# Spatial control of the origin recognition complex during multiple fission in *Chlamydomonas reinhardtii*

**DOI:** 10.64898/2026.12.11.773046

**Authors:** Gavin S Duckett, Amy E Ikui

**Affiliations:** Biology Department, Brooklyn College, Brooklyn, NY 11210, USA; The PhD Program in Biology, Graduate Center at the City University of New York, New York 10016, USA

## Abstract

DNA replication initiation in eukaryotes must be coordinated with mitosis for faithful genome inheritance. Formation of pre-replicative complexes (pre-RCs) on DNA is the first step to initiate DNA replication. Here, we investigated the dynamics of pre-RC component localization in the unicellular green alga *Chlamydomonas reinhardtii*. *Chlamydomonas* cells undergo multiple fission: repeated cycles of DNA replication, mitosis, and cytokinesis without intervening growth. In late G1, ORC subunits were nucleolar localized, but were exported to the cytoplasm at the G1/S transition, dependent on the cyclin-dependent kinases CDKA1 and CDKB1 redundantly. ORC subunits re-localized to the nucleus during mitosis and bound to chromosomes, dependent on CDKB1 and CYCB1, and were re-exported upon mitotic exit, dependent on the anaphase promoting complex. We show also that *Chlamydomonas* cells undergo partial nuclear pore complex (NPC) disassembly in mitosis. We suggest that ORC activity during multiple fission is temporally restricted to mitosis by the combination of its nuclear export at G1/S and mitotic partial NPC disassembly.

## Introduction

Eukaryotes initiate DNA replication from many genomic locations each S phase (Hu and Stillman, 2023). To maintain the genome, DNA replication must be regulated to prevent re-initiation within a replicated region until passage through mitosis. Coordination between DNA replication and mitosis is achieved by separating replication initiation regulatorily into two steps: loading of the helicase hexamer MCM2-7 onto DNA, and its activation by recruitment of additional replisome components (Costa and Diffley, 2022). Cyclin-dependent kinases (CDKs) promote helicase activation and inhibit helicase loading, preventing new MCM2-7 helicase recruitment from S phase onset until cyclin destruction at mitotic exit (Nguyen et al., 2001; Tanaka et al., 2007; Zegerman and Diffley, 2007; Siddiqui et al., 2013). MCM2-7 recruitment occurs in a stepwise manner: the Origin Recognition Complex (ORC) binds chromatin first and recruits CDC6, followed by CDT1 and MCM2-7 (Costa and Diffley, 2022). These components together are called the pre-replicative complex (pre-RC).

The regulatory scheme outlined above was established using fungal and animal models, belonging to the clade Opisthokonta. Among those models, a variety of mechanisms preventing pre-RC formation during S and G2 phases have been described (Siddiqui et al., 2013). Ubiquitin-mediated proteolysis regulates Cdc6 in *S. cerevisiae* (Drury et al., 1997; Elsasser et al., 1999; Drury et al., 2000) and *S. pombe* (Kominami and Toda, 1997; Jallepalli et al., 1997; Lopez-Girona et al., 1998) and ORC1 and CDT1 in human cells (Méndez et al., 2002; Arias and Walter, 2005; Li and Blow, 2005). Nuclear export of a Cdt1-MCM complex prevents pre-RC formation in *S. cerevisiae* (Hennessy et al., 1990; Yan et al., 1993; Dalton and Whitbread, 1995; Labib et al., 1999; Nguyen et al., 2000; Tanaka and Diffley, 2002). Inhibitory phosphorylation of ORC2 and ORC6 prevents helicase recruitment in *S. cereveisiae* (Nguyen et al., 2001; Chen and Bell, 2011; Frigola et al., 2013; Yeeles et al., 2015; Amasino et al., 2023; Lim et al., 2025), and ORC1 phosphorylation in *D. melanogaster* prevents ORC binding to chromatin (Adiji et al., 2024). These mechanisms are controlled by CDKs, connecting pre-RC regulation to the cell cycle. In the plant kingdom, maize MCM6 is excluded from the nucleus in G2 phase (Dresselhaus et al., 2006), *A. thaliana* ORC1b is targeted by the proteasome in S phase (Vergara et al., 2023), and CDT1 undergoes CDK-dependent degradation (Castellano et al., 2004), showing parallels to pre-RC regulation in budding yeast and human cells.

*Chlamydomonas reinhardtii* is a unicellular green alga and a useful representative of the plant kingdom for investigating diversity in cell biological processes. *Chlamydomonas* cells undergo a multiple fission cell cycle, comprising an extended G1 allowing for multiple size doublings followed by successive rounds of DNA replication and cell division without extended gap phases, producing 4 – 32 daughters from one mother cell (Cross and Umen, 2015; Liu et al., 2023). Multiple fission is common among green algae, and is seen also in other protists (Cavalier-Smith, 1980). *Chlamydomonas* cells presumably alternate between permitting and inhibiting pre-RC formation each round of division, but how this might be achieved is unknown. We recently characterized pre-RC components in *Chlamydomonas*, and found that the requirement for ORC and CDC6 to load MCM2-7 is conserved (Ikui et al., 2021). Here, we sought to identify a mechanism controlling pre-RC formation within the *Chlamydomonas* cell cycle.

The nuclear envelope is remodeled during mitosis in a variety of ways among eukaryotes, typically leading to loss of nucleocytoplasmic compartmentalization (Dey and Baum, 2021). In plants and animals, the nuclear envelope breaks down in an open mitosis. Contrariwise, the budding yeast *S. cerevisiae* maintains an intact nuclear envelope during a closed mitosis. In some lineages, the envelope remains mostly intact, but compartmentalization is disrupted by a variety of mechanisms, in what is called semi-open mitosis (Sazer et al., 2014). In the filamentous fungus *Aspergillus nidulans*, semi-open mitosis occurs by partial disassembly of nuclear pore complexes (NPCs), wherein inner ring and central channel NPC components dissociate from the envelope to allow free diffusion of proteins (De Souza et al., 2004; Osmani et al., 2006). *Chlamydomonas* cells keep their nuclear envelope intact and had previously been thought to undergo closed mitosis. We recently reported that nuclear proteins become delocalized during what is actually semi-open mitosis in *Chlamydomonas*, but the mechanism is unknown (Ikui et al., 2021).

We report here that the *Chlamydomonas* origin recognition complex exhibits cell cycle-dependent localization: nucleolar in G1, cytoplasmic in S, and on chromosomes in mitosis. Further, partial NPC disassembly occurs during mitosis and coincides with nuclear re-localization of ORC, suggesting a broad distribution of partial NPC disassembly among eukaryotes and that semi-open mitosis may be utilized to control the timing of cell cycle related activities.

## Results

### Pre-RC component localization during multiple fission

To identify a mechanism controlling pre-RC formation in *Chlamydomonas* cells, we fluorescently tagged ORC1, CDC6, CDT1, and MCM4 with mNeonGreen-3xFLAG (NGF) or Venus to visualize them in dividing cells by time-lapse microscopy. Cells were released from nitrogen starvation-induced quiescence by refeeding for cell cycle synchrony. Image acquisition began near the end of G1, when pre-RC components first accumulate (Ikui et al., 2021) (Fig. 1A).

**Figure 1.**
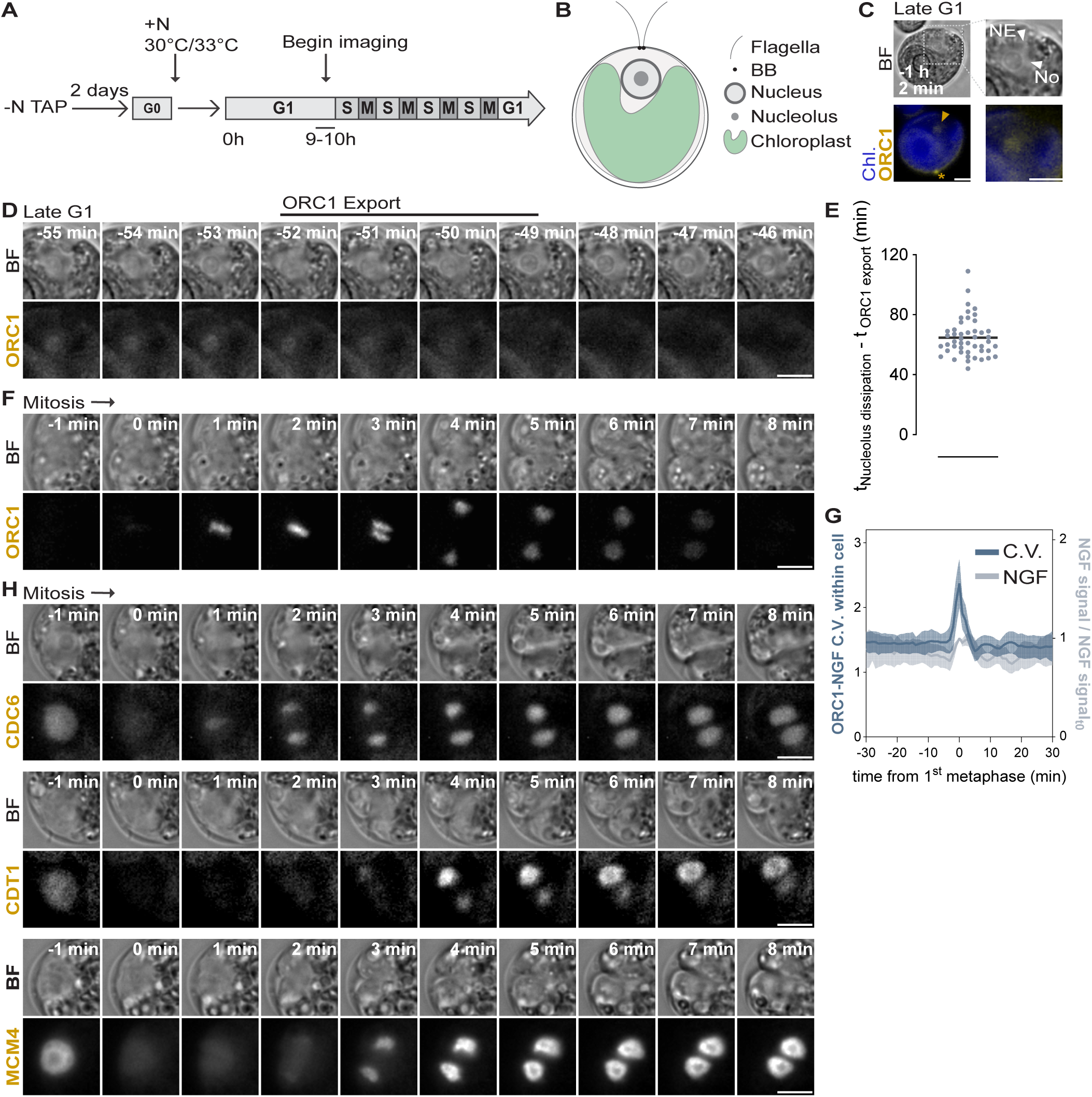
Cell cycle dependent pre-RC component localization. **(A)** Procedure used to prepare division-cycle cells for timelapse imaging. Cells were synchronized by nitrogen deprivation (-N TAP plates), then released into G1 by refeeding (+N TAP plates) at either 30°C or 33°C, and collected for imaging when the majority of cells are near S phase onset (9-10h). A four-division cycle is shown, but division number varies. **(B)** Diagram showing selected features of *Chlamydomonas* cells. BB = basal bodies. Flagella retract upon division cycle entry, so are not present in most brightfield images shown. **(C)** Nucleolar ORC1-mNeonGreen-3xFLAG (ORC1-NGF) in a late G1 cell. Left: Brightfield and fluorescence images of the whole cell. Autofluorescence background (blue) is overlaid onto the mNeonGreen channel (yellow). Yellow arrow: nuclear localized ORC1-NGF. Asterisk: the eyespot, which typically disappears upon division cycle entry. Right: Magnified area showing nucleus. NE = nuclear envelope. No = nucleolus. t0 = first mitotic entry marked by nucleolus dissipation. Scale bars 5 μm. **(D)** ORC1-NGF nuclear export. t0 = first mitotic entry marked by nucleolus dissipation. Scale bar 5 μm. **(E)** Timing of ORC1-NGF export completion relative to nucleolus dissipation at first mitotic entry. n = 47. **(F)** ORC1-NGF localization during the first mitosis. t0 = nucleolus dissipation. Scale bar 5 μm. **(G)** Coefficient of variation of ORC1-NGF signal within cells (blue), and total NGF signal (gray), in a 1-hour window centered on metaphase. Line shows average, shaded area shown standard deviation. n = 11. **(H)** CDC6-NGF, CDT1-NGF, or MCM4-Venus localizations during the first mitosis. t0 = first mitotic entry marked by nucleolus dissipation. Scale bars 5 μm.

In late G1 cells, ORC1 was weakly visible in the nucleus, and enriched in the nucleolus (Fig. 1B-C). Nuclear localized ORC1 eventually disappeared across a 3 – 4 minute period (Fig. 1D). This event, for now termed export, occurred an average of 65 (s.d. = 13) minutes before the first mitotic entry, marked by nucleolus dissipation (Fig. 1E). ORC1 remained absent from the nucleus during S phase, but became nuclear localized in mitosis, when it appeared as puncta that aggregated in the center of the nucleus at metaphase before splitting into two parts (Fig. 1F), suggesting association with mitotic chromosomes. After nuclear division, ORC1 quickly disappeared from daughter nuclei. While total ORC1-NGF signal was mostly constant before and after mitosis, the coefficient of variation of ORC1-NGF signal within cells showed a sharp peak centered around metaphase, indicating re-localization of existing ORC1 (Fig. 1G). This pattern repeated each round of mitosis (Fig. S1, Video S1).

We previously reported that MCM4 is nuclear localized outside of mitosis (Ikui et al., 2021). CDC6 and CDT1 showed a similar localization pattern (Fig. S1). All three proteins were nucleoplasmic after accumulating in late G1, and remained so for the duration of S phase. Upon mitotic entry, CDC6, CDT1, and MCM4 became dispersed in both the nucleoplasm and cytoplasm (Fig. 1H). This pattern is in agreement with the previously described delocalization of nuclear proteins in mitosis (Ikui et al., 2021). CDC6, after initial delocalization, aggregated in the nuclear center before segregating into two parts, similar to ORC1. CDT1 and MCM4 remained delocalized for 3 – 4 minutes before re-localizing to daughter nuclei following nuclear division (Fig. 1H). All three proteins were stable until the last round of division (Fig. S1), indicating that unlike in other taxa, the pre-RC is not regulated by degradation of individual components, limiting the possibilities instead mostly to direct inhibition or ORC localization.

### An ORC1-5 complex binds to chromosomes in mitosis

To confirm whether ORC1 associates with chromosomes during mitosis, we labelled an H3 histone (HTR1) with mScarletI-3xFLAG (ScF) for dual-label live cell imaging. As expected, ORC1 co-localized with HTR1 while visible in the mitotic nucleus (Fig. 2A). To further examine ORC1’s binding to chromosomes, we performed chromatin immunoprecipitation and sequencing (ChIP-Seq) using ORC1-NGF as bait, and MCM4-mScF for comparison. To enrich for cells with chromosome-bound ORC1, we used the temperature sensitive (ts) mutant allele *cdc27-6*, which at 33°C blocks anaphase onset (Tulin and Cross, 2014; Atkins and Cross, 2018; Pecani et al., 2022) (discussed later, see Fig. 5B). For MCM4, we used the *rnr1-1* ts allele, which blocks DNA replication initiation while maintaining DNA-bound MCM4 (Ikui et al., 2021). We recovered DNA fragments from both bait proteins, and identified discrete peaks in enrichment (Fig. 2B). Across the genome, 48.8% of ORC1 peaks overlapped with an MCM4 peak, and 78.5% of MCM4 peaks overlapped with an ORC1 peak. Despite the *Chlamydomonas* genome being ∼77% gene content, peaks frequently occurred in intergenic regions, particularly at transcription start and termination sites (Fig. 2C). These ChIP-Seq results indicate that co-localization of ORC1 and HTR1 in mitosis reflects ORC1 binding at specific genomic locations, likely leading to pre-RC formation.

**Figure 2.**
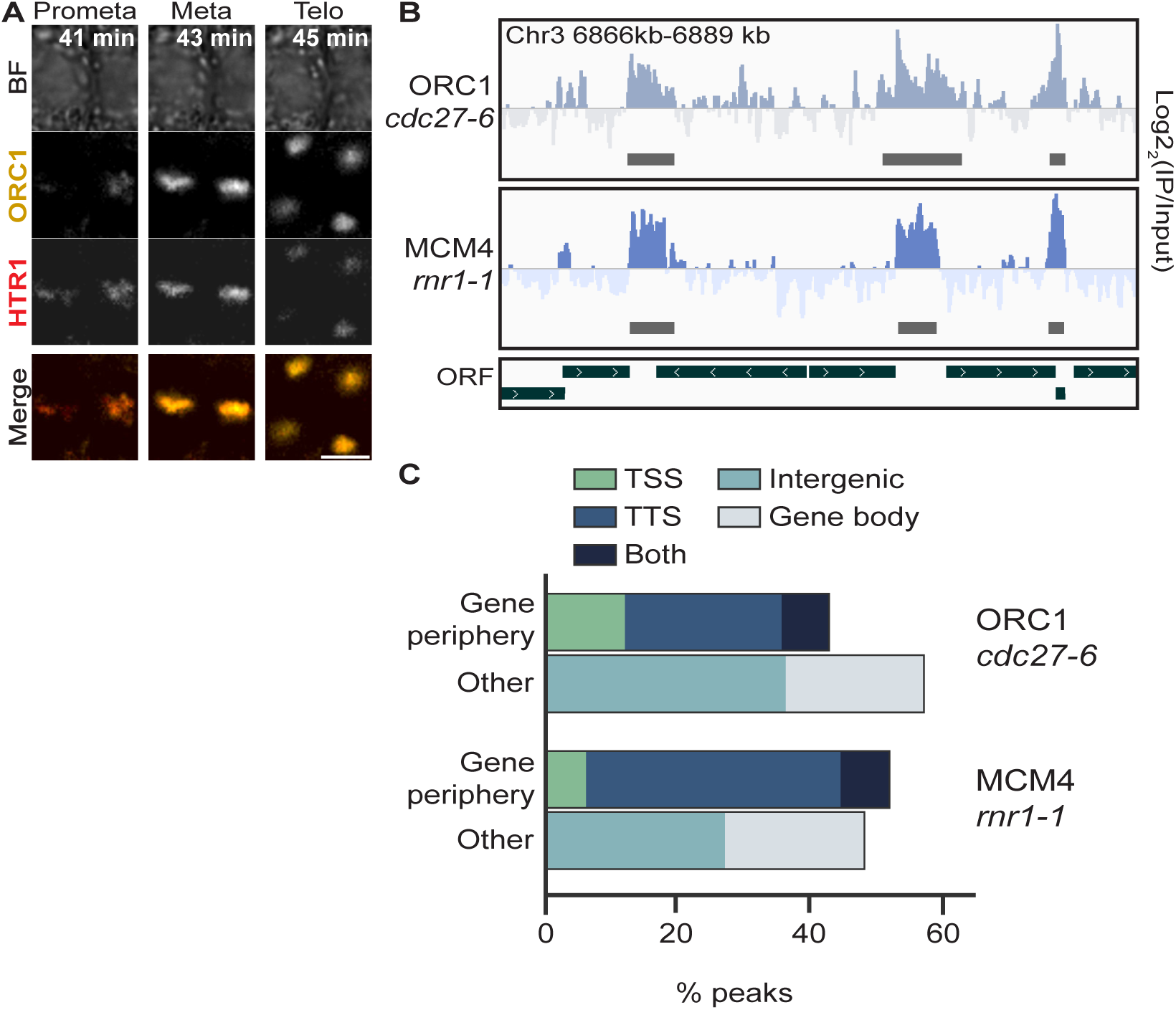
ORC associates with chromosomes in mitosis. **(A)** ORC1-mNeonGreen-3xFLAG (ORC1-NGF) and HTR1-mScarletI-3xFLAG (HTR1-ScF) in sister cells. Second mitosis shown due to consistently weak HTR1-ScF signal during the first. t0 = first mitotic entry marked by nucleolus dissipation. Scale bar 5 μm. **(B)** ChIP-Seq analyses of ORC1-NGF from arrested *cdc27-6* cells and MCM4-ScF from arrested *rnr1-1* cells. Example genomic tracks show genomic positions 6,866,000-6,889,000 on chromosome 3 from reference genome v6.0^39^. y-axis: Enrichment (log_2_) vs. input. Darker colors are positive values. Grey bars indicate peaks identified by MACS2. ORF panel shows gene annotations, arrows indicate + or – strand. **(C)** Distributions of ORC1-NGF and MCM4-ScF ChIP-Seq peak locations relative to open reading frames. TSS = transcription start site. TTS = transcription termination site. Presence at TSS or TTS was defined by a peak overlapping the 1 bp immediately up or downstream. All peaks not qualifying were classed as ‘other’. Average peak lengths were 955 bp (ORC1-NGF) and 910 bp (MCM4-ScF).

The *Chlamydomonas* genome encodes homologs of ORC1-6, all expressed specifically during the division cycle (Strenkert et al., 2019). We asked whether ORC1 localization patterns represent the whole ORC complex or ORC1 alone. To address this, we first performed affinity purification and mass spectrometry using ORC1-NGF as bait and an NLS-NGF construct as a control. Cells were synchronized by nitrogen deprivation as described above and collected 13 hours after release into G1 to obtain the maximum proportion of cells in the division cycle (Fig S2A). ORC2-5 were among the most enriched proteins detected (Fig. 3A), suggesting these proteins form a complex with ORC1 during the division cycle, as would be expected from sequence conservation. Besides ORC subunits, nuclear pore complex (NPC) components were prominently enriched (Fig. S2B). NUP93, NUP155, and PNET1 (identified as an NPC component in *Arabidopsis*) (Tang et al., 2020; Fang et al., 2025) were most highly enriched. Overall, all known inner ring complex and central channel components, and some cytoplasmic filament and nuclear basket components were recovered, but no outer ring complex components (Fig. S2B). There is precedent for ORC-NPC interactions in *D. melanogaster* (Richards et al., 2022), though not with this subcomplex specificity. Besides MCM3 and MCM5 being weakly enriched, other pre-RC components were not detected.

**Figure 3.**
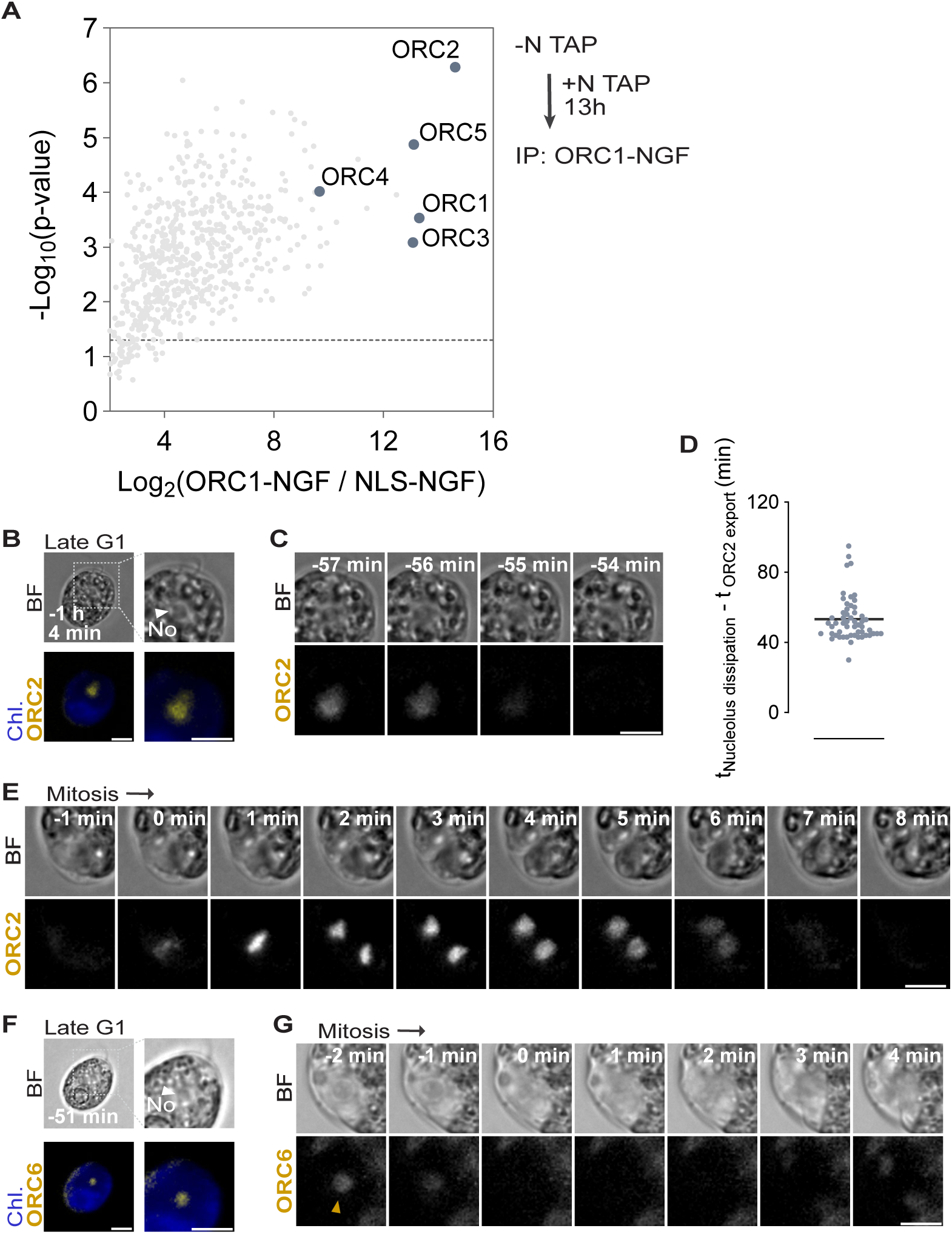
ORC comprises ORC1-5 during division cycles. **(A)** Mass spectrometry analysis of affinity purified samples using ORC1-NGF as bait in dividing cells. Plot shows proteins with minimum 2-fold enrichment relative to NLS-NGF control. Enrichment values are averages of three biological replicates. Dotted line indicates p-value=0.05. **(B)** Nuclear ORC2-NGF in a late G1 cell. Left: Brightfield and fluorescence images of the whole cell. Autofluorescence background (blue) is overlaid onto the mNeonGreen channel (yellow). Right: Magnified area showing nucleus. No = nucleolus. Scale bars 5 μm. **(C)** ORC2-mNeonGreen-3xFLAG (ORC2-NGF) nuclear export in late G1. t0 = first mitotic entry marked by nucleolus dissipation. Scale bar 5 μm. **(D)** Timing of ORC2-NGF export completion relative to nucleolus dissipation at first mitotic entry. n = 54. **(E)** ORC2-NGF during the first mitosis. t0 = first mitotic entry marked by nucleolus dissipation. Scale bar 5 μm. **(F)** Nuclear ORC6-NGF in a late G1 cell. As in B. **(G)** ORC6-NGF during the first mitosis. t0 = first mitotic entry marked by nucleolus dissipation. Scale bar 5 μm.

We next visualized ORC2 to verify whether it follows the same localization pattern as ORC1. ORC2 also was nucleolar localized in late G1 (Fig. 3B-C) and eventually exported with similar timing to ORC1 (Fig. 3D). ORC2 also re-localized to the nucleus in mitosis, when it had a pattern indistinguishable from ORC1 (Fig. 3E, Fig. S1, Video S2). Based on the mass spectrometry and microscopy results, we conclude that ORC is translocated as a complex.

We also visualized ORC6, which was absent from the mass spectrometry analysis. Consistent with the affinity purification results, ORC6 showed a localization pattern distinct from that of ORC1 and ORC2. ORC6 localized to the nucleolus in late G1 cells (Fig. 3F), but unlike ORC1 and ORC2, was never exported from the nucleus. Instead, ORC6 remained nucleolar throughout the division cycle (Fig S1, Video S3). During mitosis, when the nucleolus dissipates, ORC6 showed no nuclear aggregation like that seen for ORC1/ORC2 and CDC6 (Fig. 3G, Fig. S1). These observations confirm that ORC6 is not in complex with ORC1-5, both during S phase and when the complex binds chromosomes during mitosis.

Overall, we conclude that an ORC1-5 complex alternates between being absent from the nucleus in S phase and binding to chromosomes during mitosis. Since this alternating localization should restrict pre-RC formation during multiple fission, we investigated control of ORC localization further.

### ORC nuclear export is coupled to G1/S

Given the timing of ORC1 nuclear export relative to the first mitosis (Fig. 1E), we posited that export occurs at or shortly before the G1/S transition. Since S phase duration in *Chlamydomonas* cells is unknown, we visualized the DNA replication protein PCNA, which forms nuclear foci while DNA replication is active and has been used as an S phase marker (Leonhardt et al., 2000; Wang et al., 2025). Consistent with their being coincident with DNA replication, PCNA foci appeared and disappeared once preceding each division, and not following the final division (Fig. S3A, Video S4). In cells undergoing predominantly either three or four divisions, the first S phase lasted an average of 31.5 (s.d. = 3.8) minutes, and subsequent S phases lasted 26.4 (s.d. = 4.3), 33.8 (s.d. = 5.6), and 40.7 (s.d. 7.7) minutes on average, in order (Fig. S3B). The interval between disappearance of PCNA foci (end of S) and PCNA delocalization (prometaphase) was consistent between second, third, and fourth S phases (avg. = 10.1 min, s.d. = 2.1), but longer for the first (avg = 17.1 min, s.d. = 3.5) (Fig. S3C).

We compared the timing of ORC1 export and PCNA foci appearance in dual-labelled cells (Fig. 4A). The two events were tightly coupled in time; ORC1 export began 0 – 4 minutes before PCNA foci appeared, and completed −1 – 3 minutes after (Fig. 4B). This indicates that ORC1 export is simultaneous to DNA replication onset.

**Figure 4.**
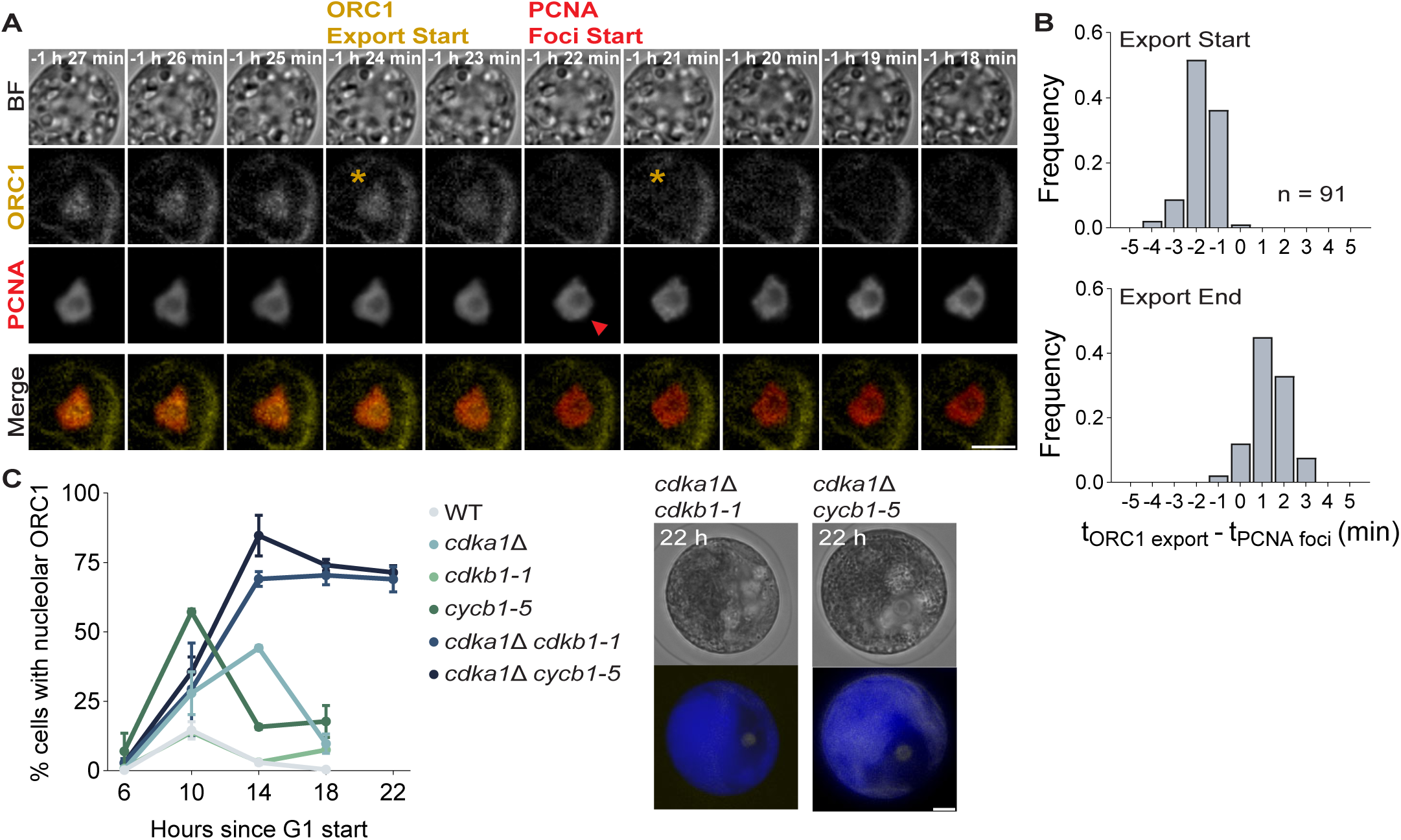
ORC1 nuclear export occurs at G1/S. **(A)** ORC1-mNeonGreen-3xFLAG (ORC1-NGF) and PCNA-mScarletI-3xFLAG (PCNA-ScF) at the G1/S transition. Yellow asterisks: start and end of ORC1-NGF export. Red arrow: onset of PCNA-ScF foci. t0 = first mitotic entry marked by nucleolus dissipation. Scale bar 5 μm. **(B)** Timing of ORC1-NGF export relative to appearance of PCNA-ScF foci, measured by either start (top) or end (bottom) of ORC1-NGF export. n = 91. **(C)** Fractions of cells with visible nucleolar ORC1-NGF in cell cycle mutants. Counts were restricted to intact cells with nucleoli discernible by brightfield. Data are from three replicates per genotype. n > 100 per replicate for each data point, except two replicates each of *cdkb1-1* (n = 75, 98) and *cycb1-5* (n = 54, 66) at 18h due to excessive cell lysis, and one replicate each of *cdka1*Δ *cdkb1-1* at 14h (n = 92) and *cdka1*Δ *cycb1-5* at 18h (n = 75). Right: Representative images of G1 arrested *cdka1*Δ *cdkb1-1* and *cdka1*Δ *cycb1-5* double mutants 22h post refeeding. Autofluorescence background (blue) is overlaid onto the mNeonGreen channel (yellow). Scale bar 5 μm.

To further test the connection between ORC1 export and the G1/S transition, we used mutants in CDKA1, CDKB1, and CYCB1. Inactivation of the plant-specific CDKB1 or its cyclin partner CYCB1 (Pecani et al., 2022) using temperature-sensitive alleles blocks cell cycle progression before mitotic entry, after one round of DNA replication (Tulin and Cross, 2014). Strains deleted for CDKA1, the plant homolog of opisthokont Cdk1, can complete a full division cycle, albeit with a delay (Tulin and Cross, 2014; Atkins and Cross, 2018). Knocking out CDKA1 in a *cdkb1-1* or *cycb1-5* background, however, prevents DNA replication entirely (Tulin and Cross, 2014). To determine whether these CDKs regulate ORC export, we monitored ORC1 nuclear export in single and double mutant backgrounds by imaging cells at intervals after release into G1 and scoring the fraction of cells with nucleolar ORC1.

In all strains tested, nucleolar ORC1 first accumulated at the timepoint 10 hours after refeeding, when cells were predominantly still in G1 (Fig. 4C, Fig S4). In wild type, *cdkb1-1*, or *cycb1-5* strains, the fraction of cells with nucleolar ORC1 decreased at 14 hours, when most cells had undergone DNA replication. Consistent with their delayed DNA replication (Fig. S4), *cdka1*Δ cells instead had a peak at 14 hours post refeeding, decreasing at 18 hours. Unlike the wild type and single mutants, *cdka1*Δ *cdkb1-1* or *cdka1*Δ *cycb1-5* double mutants maintained high fractions of cells with nucleolar ORC1, with averages between 69 and 71% of cells (*cdka1*Δ *cdkb1-1*) or 71 and 85% (*cdka1*Δ *cycb1-5*) at the 14 to 22 hour timepoints (Fig. 4C). This indicates that CDKA1 and CYCB1-CDKB1 redundantly promote ORC nuclear export at G1/S, similar to their redundantly promoting DNA replication initiation.

Since ORC1 export depended on CDKA1 and CDKB1, we asked whether ORC1 itself is phosphorylated. We analyzed ORC1 phosphorylation status in the mutant backgrounds described above using Phos-tag gels, and observed increased electrophoretic mobility in *cdka1*Δ *cdkb1-1* or *cdka1*Δ *cycb1-5* double mutants compared to the wild type and single mutants (Fig. S5A), indicating reduced ORC1 phosphorylation in the double mutants. We also analyzed ORC1 phosphorylation over time after release into G1 (Fig. S5B-D). Although both upper and lower bands were present at all timepoints when ORC1 was detectable (Fig. S5C), the fraction of ORC1 phosphorylated increased as cells underwent G1/S, simultaneous to a sharp increase in total ORC1 (Fig. S5D). ORC1 phosphorylation therefore mirrors ORC1 export; dependent redundantly on CDKA1 and CDKB1, and occurring at G1/S. We were unable to obtain strains expressing ORC1 with amino acid substitutions at putative CDK phosphorylation sites, so cannot draw conclusions about the significance of ORC1 phosphorylation.

### CYCB1-CDKB1 driven mitotic entry promotes relocalization of ORC to the nucleus

We next analyzed ORC1 localization changes during S/M cycles. First, we observed ORC1 localization in *cdkb1-1* or *cycb1-5* mutants by timelapse imaging. Both *cdkb1-1* and *cycb1-5* cells entered cell cycle arrest without accumulating ORC1 in the nucleus (Fig. 5A, Video S5), demonstrating that mitotic entry is necessary for ORC to access chromosomes. We next examined ORC1 localization in *cdc27-6* or *cdc20-1* temperature-sensitive mutants. CDC27 and CDC20 are components of the anaphase promoting complex (APC)-CDC20 holoenzyme, and their inactivation blocks anaphase onset (Tulin and Cross, 2014; Pecani et al., 2022). In both *cdc27-6* and *cdc20-1* cells, ORC1 accumulated in the nuclear center as in the wild type upon mitotic entry, and this localization persisted during metaphase arrest (Fig 5B, Video S6). APC^CDC20^ activity therefore is necessary for ORC to dissociate from chromosomes and leave the nucleus. To confirm whether the appearance and disappearance of nuclear ORC1 is due to re-localization rather than protein synthesis and degradation, we quantified ORC1 by immunoblotting. ORC1 was present at similar amounts in mutants arrested before (*cdkb1-1* and *cycb1-5*) or after (*cdc27-6* and *cdc20-1*) mitotic entry (Fig. 5C), consistent with total fluorescence quantification (Fig. 1G). This indicates that ORC is cytoplasmic in S phase, but too dilute to be distinguished from the fluorescence background.

**Figure 5.**
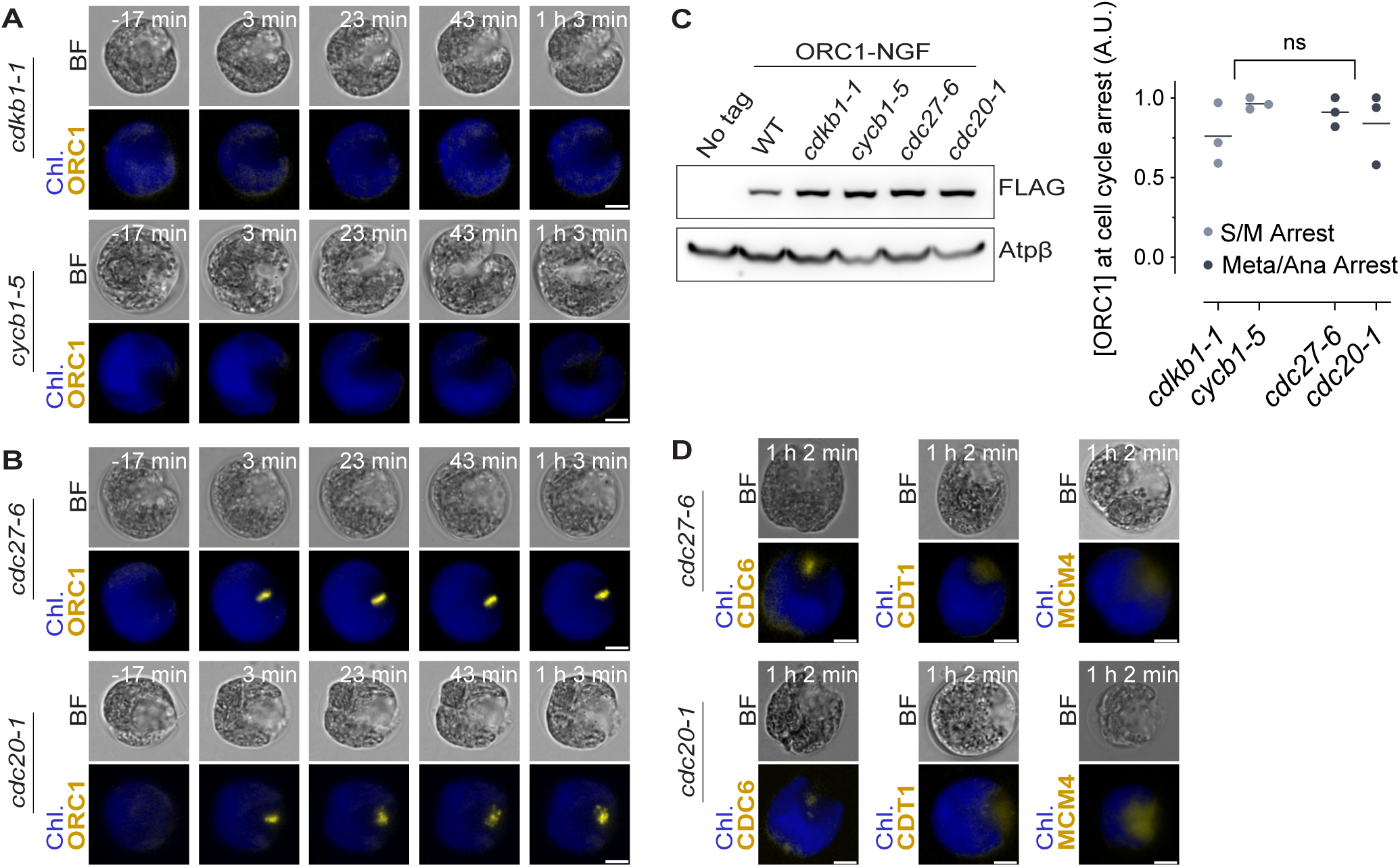
CYCB1-CDKB1 and APC^CDC20^ are required for ORC1 re-localization. **(A)** ORC1-mNeonGreen-3xFLAG (ORC1-NGF) localizations in *cdkb1-1* or *cycb1-5* cells entering cell cycle arrest before mitotic entry. Autofluorescence background (blue) is overlaid onto the mNeonGreen channel (yellow). t0 = cleavage furrow formation. Scale bars 5 μm. **(B)** ORC1-mNeonGreen-3xFLAG (ORC1-NGF) localizations in *cdc27-6* or *cdc20-1* cells entering metaphase arrest. t0 = nucleolus dissipation at mitotic entry. Scale bars 5 μm. **(C)** ORC1-NGF protein amounts 14 hours after release into G1 in the indicated cell cycle mutants. Top: anti-FLAG and Atpβ (loading control) immunoblots. Bottom: Quantification of signal in blots from three biological replicates per ts mutant. ns: p>0.05, Welch’s t-test. **(D)** CDC6-NGF, CDT1-NGF, and MCM4-Venus localizations in *cdc27-6* or *cdc20-1* cells during metaphase arrest. t0 = first mitotic entry marked by nucleolus dissipation. Scale bars 5 μm.

We also examined the localization of other pre-RC components in *cdc27-6* or *cdc20-1* mutants. CDC6 accumulated in the nuclear center upon miotic entry in these mutants, and this localization persisted during metaphase arrest (Fig. 5D), as for ORC1. In contrast, CDT1 and MCM4 remained delocalized during metaphase arrest, without accumulating in the nuclear center (Fig. 5D). This indicates that CDT1 and MCM2-7 recruitment requires APC^CDC20^ driven anaphase onset. Although we do not know if ORC and CDC6 are in complex, we can speculate that there is partway pre-RC formation at metaphase.

### Re-localization of ORC to the nucleus coincides with increased nuclear envelope permeability

If exclusion of ORC from the nucleus prevents pre-RC formation in S phase, its re-localization to the nucleus is a controlling step for initiating subsequent DNA replication during multiple fission. We therefore asked what controls this localization change.

Although CYCB1 and CDKB1 were required for nuclear re-localization of ORC1, these proteins also promoted ORC1 export at G1/S, so it is unlikely that CYCB1-CDKB1 directly promotes ORC import into the nucleus. ORC re-localization is more likely a consequence of mitotic entry promoted by CYCB1-CDKB1. Given the timing of ORC nuclear re-localization and subsequent re-export in mitosis, we hypothesized that ORC localization is controlled by changes to nuclear envelope (NE) permeability during mitosis, which we previously demonstrated to occur in *Chlamydomonas* cells (Ikui et al., 2021).

To test this hypothesis, we asked whether re-localization of ORC1 to the nucleus ever occurs before the increase in NE permeability. As a marker of the latter, we used delocalization of MCM4 (Fig 6A). In dual-labelled cells, ORC1 never appeared before mitotic MCM4 delocalization, consistent with NE permeability controlling ORC re-localization (Fig 6B). While we cannot rule out that ORC localization is also actively regulated, this result implies that during normal mitotic progression, ORC becomes nuclear only after NE permeability increases.

**Figure 6.**
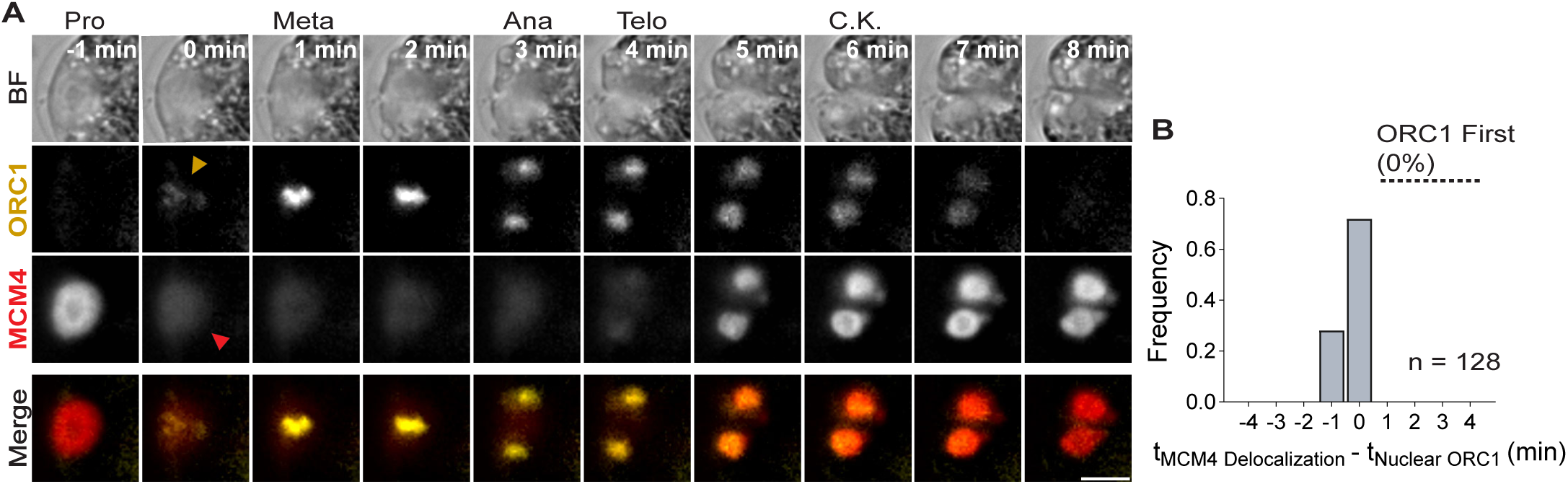
ORC1 re-localization to the nucleus never precedes mitotic MCM4 delocalization. **(A)** ORC1-mNeonGreen-3xFLAG (ORC1-NGF) and MCM4-mScarletI-3xFLAG (MCM4-ScF) during the first mitosis. Yellow arrow: Appearance of nuclear ORC1-NGF. Red arrow: MCM4-ScF after delocalization. t0 = first mitotic entry marked by nucleolus dissipation. Scale bar 5 μm. **(B)** Timing of ORC1-NGF appearance in the nucleus at mitosis relative to delocalization of MCM4-ScF, scored manually. n = 128.

### Nuclear pore complexes are partially disassembled during mitosis

We next asked what causes the mitotic increase in NE permeability. In *Aspergillus nidulans*, semi-open mitosis is achieved by removal of NPC inner ring and central channel components while the outer rings remain embedded in the envelope (De Souza et al., 2004; Osmani et al., 2006). To determine if partial NPC disassembly occurs in *Chlamydomonas* cells, we visualized five NPC components in dividing cells. NUP133 and NUP43, components of the outer ring Y-complex, remained localized to the NE during mitosis, as did the inner ring component NUP155 (Fig. 7A). The inner ring component NUP93 and the central channel component NUP62, however, both became delocalized during mitosis, and re-localized to the NE upon mitotic exit (Fig. 7A, Video S7). These results indicate that mitotic partial NPC disassembly occurs in *Chlamydomonas* cells.

**Figure 7.**
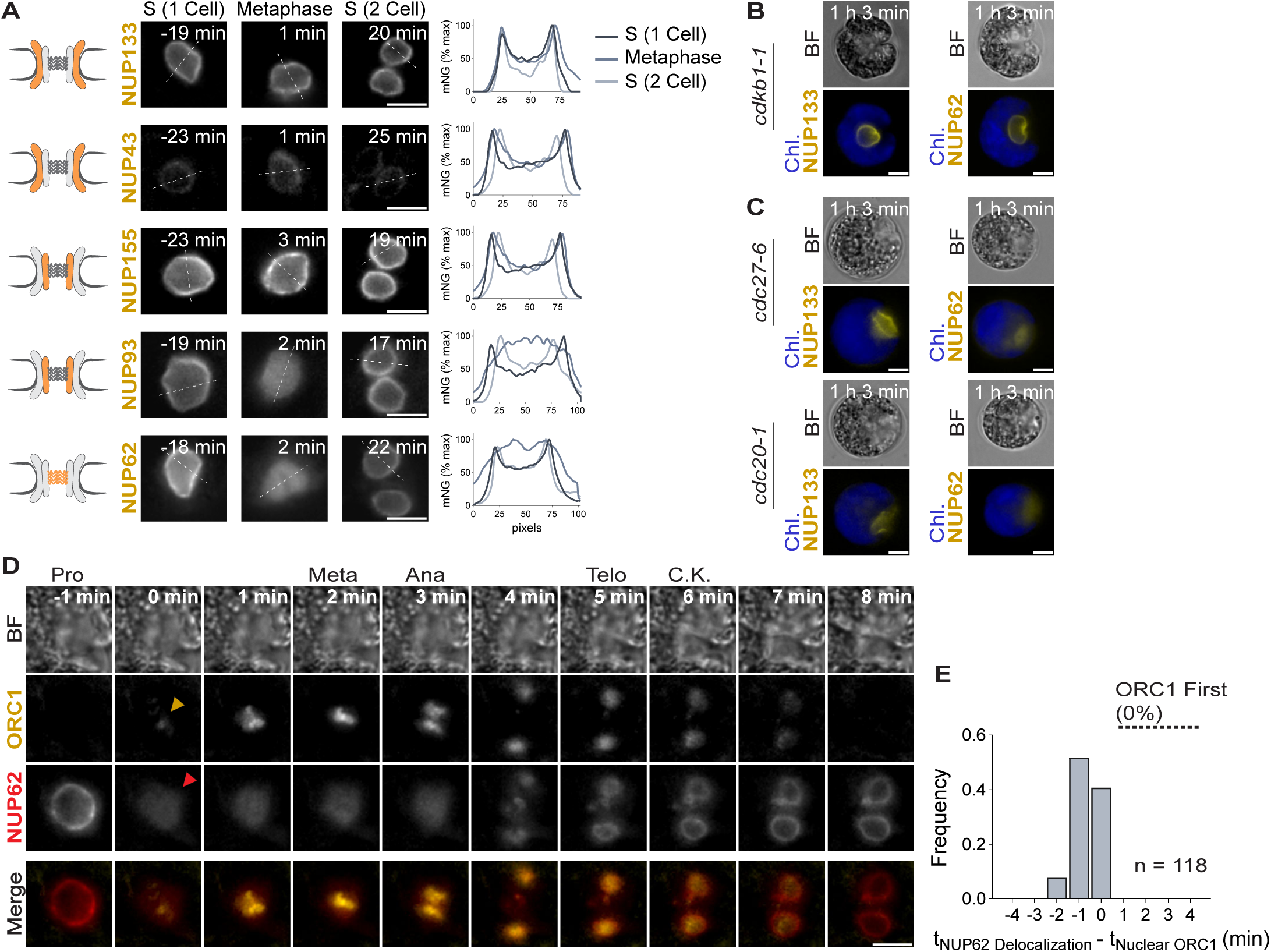
Partial nuclear pore complex disassembly during mitosis. **(A)** NUP133, NUP43, NUP155, NUP93 and NUP62 in dividing cells, visualized by mNeonGreen-3xFLAG (-NGF) tags. Left: Diagrams indicating NPC subcomplex (colored orange, from top to bottom: outer ring, inner ring, central channel) of corresponding nucleoporin. Right: Quantification of NGF signal along dashed lines in corresponding fluorescent images. t0 = first mitotic entry marked by nucleolus dissipation. Scale bars 5 μm. **(B)** NUP133-NGF or NUP62-NGF in *cdkb1-1* cells at cell cycle arrest. Autofluorescence background (blue) is overlaid onto the mNeonGreen channel (yellow). t0 = cleavage furrow formation. Scale bars 5 μm. **(C)** NUP133-NGF or NUP62-NGF in *cdc27-6* or *cdc20-1* cells at cell cycle arrest. t0 = mitotic entry marked by nucleolus dissipation. Scale bars 5 μm. **(D)** ORC1-NGF and NUP62-mScarletI-3xFLAG (NUP62-ScF) during the first mitosis. Yellow arrow: nuclear ORC1-NGF. Red arrow: NUP62-ScF after delocalization. Scale bar 5 μm. **(E)** Timing of ORC1-NGF appearance in the nucleus at mitosis relative to delocalization of NUP62-ScF, scored manually. n = 118.

To confirm the relationship between cell cycle progression and partial NPC disassembly, we visualized NUP133 and NUP62 in *cdkb1-1*, *cdc27-6*, and *cdc20-1* backgrounds. Both NUP133 and NUP62 remained localized to the NE during cell cycle arrest in the *cdkb1-1* background (Fig. 7B, Video S8), indicating that CYCB1-CDKB1 activity is required for partial NPC disassembly. During metaphase arrest in *cdc27-6* and *cdc20-1* backgrounds, NUP133 remained mostly localized to the NE, although this localization appeared to become destabilized during prolonged metaphase arrest (Fig. 7C, Video S9). NUP62 in the *cdc27-6* and *cdc20-1* backgrounds became delocalized upon mitotic entry as in the wild type, and remained delocalized during metaphase arrest, indicating that APC^CDC20^ activity is needed for re-assembly of NPCs.

Finally, we compared the timing of ORC1 re-localization to the nucleus and NUP62 delocalization at mitotic entry (Fig. 7D). As with MCM4 delocalization, ORC1 never appeared in the nucleus before NUP62 delocalization (Fig. 7E), consistent with partial NPC disassembly controlling the timing of ORC’s access to chromosomes.

## Discussion

We have demonstrated distinct localization patterns between pre-RC components in *Chlamydomonas*. ORC is exported from the nucleus at the G1/S transition. As a consequence, ORC’s presence in the nucleus thereafter is apparently determined by changing nuclear envelope permeability. This would allow pre-RC formation to be restricted to mitosis, when permeability is increased, without the need for intrinsic ORC modification between S and M or changing protein amounts. Interestingly, this is the mechanism for preventing re-replication proposed for *Xenopus laevis* egg extracts by Blow and Laskey (Blow and Laskey, 1988) before the identification of ORC (Bell and Stillman, 1992). In general, such mechanisms should achieve more robust coupling between mitotic entry and a localization change than the two events being triggered independently. This might be particularly useful in cells which undergo rapid sequential rounds of mitosis, like green algae dividing by multiple fission. Other examples have been reported of normally cytosolic proteins with nuclear functions in mitosis: the transcriptional inhibitors TTF2 and Gdown1 in metazoans (Girdham and Glover, 1991; Jiang et al., 2004; Ball et al., 2022), Condensin I and PICH involved in mitotic chromosome processing (Ono et al., 2004; Nielsen et al., 2015; Eykelenboom et al., 2025), and HSP104 involved in nucleolar quality control in the filamentous fungus *Magnaporthe oryzae* (Rogers et al., 2026). In *Schizosaccharomyces pombe*, mitotic spindle disassembly and resolution of telomere entanglements both require compartment mixing that occurs due to increased nuclear envelope permeability specifically in the anaphase bridge (Lucena et al., 2015; Expósito-Serrano et al., 2020; Dey et al., 2020; Nageshan et al., 2024). In the opposite direction, release of a nuclear pool of the translation initiation factor eIF1 alters start codon selection during mitosis in human cells (Ly et al., 2024). Nuclear exclusion or sequestration of a protein may be a common mechanism to achieve cell cycle dependent control of compartment-specific activities.

The inner ring nucleoporin NUP93 and the central channel nucleoporin NUP62 both dissociated from the nuclear envelope during mitosis, while the outer ring components NUP133 and NUP43 and the inner ring component NUP155 remained (Fig. 7A). Based on these proteins’ positions in NPCs (Mosalaganti et al., 2018; Fernandez-Martinez and Rout, 2021), it is likely that only the outer rings remain intact, similar to the situation in *A. nidulans* (Osmani et al., 2006). Without other structural changes, this would be expected in *Chlamydomonas* to result in an open channel of ∼102 nm (Mosalaganti et al., 2018), which would allow free diffusion of most proteins. However, depletion of NUP62 before post mitotic NPC reassembly in human cells prevented dilation of the outer ring to its normal size (Zhang et al., 2025), so the resulting pore in *Chlamydomonas* may not be that large. Regardless of the exact size, the selectivity of the nuclear pore is established by FG-repeat containing central channel nucleoporins (Patel et al., 2007; Hülsmann et al., 2012), including NUP62, so partial NPC disassembly should be enough to decompartmentalize the nucleoplasm.

Notably, NUP155 is the only inner ring component in *A. nidulans* that remains localized to the NE in mitosis (Osmani et al., 2006). That NUP155 but not NUP93 remains in the NE during mitosis in *Chlamydomonas* cells suggests that the extent or mechanism of partial NPC disassembly may be well conserved between these two evolutionarily distant species. Since its first description in *A. nidulans* (De Souza et al., 2004), mitotic partial NPC disassembly has been reported for another fungus, *Aureobasidium pullulans* (Petrucco et al., 2024), and for the Amoebozoan *Dictyostelium discoideum* (Mitic et al., 2022). Its occurrence in green algae suggests that partial NPC disassembly is widely distributed among eukaryotes.

At metaphase, both ORC and CDC6 accumulate on chromosomes. CDT1 and MCM2-7 are not recruited until after anaphase onset, when ORC begins to be re-exported to the cytoplasm. Assuming the mechanism is conserved between *Chlamydomonas* and opisthokonts, MCM2-7 loading must occur during the brief (∼5 minute) window in which both ORC and MCM2-7 are in daughter nuclei (Fig. 6A). Because ORC nuclear export at G1/S depends on CDKA1 and CDKB1, this mechanism is analogous to CDK-dependent ORC regulation in other taxa, but allows for repeated alternations during multiple fission without reversing the initial inhibitory switch.

Exclusion of ORC from the nucleus should on its own prevent re-formation of pre-RCs during S phase, but there may be as in other taxa multiple redundant controls doing so (Siddiqui et al., 2013). MCM4 not accumulating on chromosomes during metaphase arrest (Fig. 5D) reveals the presence of another mechanism inhibiting pre-RC formation, although that mechanism may not be active during S phase. It is also interesting to note that the context in which MCM2-7 loading likely occurs for the first and subsequent S phases is not the same; with ORC nucleolar and CDK activity likely accumulating in late G1, and with condensed chromosomes and rapid APC^CDC20^-dependent CYCB1 degradation during mitotic exit.

Mass spectrometry and microscopy results indicate that the *Chlamydomonas* ORC comprises ORC1-5, without ORC6. Although we cannot rule out that ORC6 is in complex with ORC1-5 when ORC1 and ORC2 are nucleolar in late G1, ORC6 at least does not participate when ORC binds to DNA at metaphase (Fig. 3G, Fig. S1). Consistent with this, a C-terminal YxxWK motif necessary for *Drosophila* ORC6 to associate with ORC1-5 (Bleichert et al., 2013) is absent in *Chlamydomonas* and other Chlorophyceaens. If an ORC subunit were to be lost from the complex, ORC6 is the most likely candidate; it has the least sequence conservation of the originally identified ORC subunits (Duncker et al., 2009; Aves et al., 2012), is not strictly necessary for MCM2-7 loading using human proteins *in vitro* (Yang et al., 2024), and has been repeatedly recovered in sub-stoichiometric amounts when ORC is extracted from vertebrate cells (Dhar and Dutta, 2000; Vashee et al., 2001; Gillespie et al., 2001; Siddiqui and Stillman, 2007; Thomae et al., 2011). Animal ORC6 is still part of the ORC complex, however, and participates in MCM2-7 loading (Yang et al., 2024). That *Chlamydomonas* ORC6 may not therefore indicates a divergence in function. ORC6, like other ORC subunits, has been shown to function outside of MCM2-7 loading, including a role in cytokinesis in animals (Prasanth et al., 2002; Chesnokov et al., 2003; Bernal and Venkitaraman, 2011), and in ribosome biogenesis in human cells (Kurniawan et al., 2024), which given its nucleolar localization may be operating in *Chlamydomonas*. It is an interesting question what functions, if any, *Chlamydomonas* ORC6 has.

## Methods

### Strains and culture conditions

Strains are isogenic with CC-4402/CC-4403. All strains are listed in Table S1. Cells were maintained on TAP plates (1.5% agar) (Harris et al., 2009) illuminated at 50-60 μmol m^-2^ s^-1^ PPFD at 22°C.

To achieve cell cycle synchrony, cell cycle exit was induced by suspending cells in TAP liquid media with 700 μM NH_4_Cl (1/10th the standard concentration) and plating on nitrogen free TAP (-N TAP) plates. After two days under light at 22°C, cells were re-plated to nitrogen replete TAP media and transferred to either 30°C or 33°C at 100 μmol m^-2^ s^-1^ PPFD to release cells into G1. Strains with a ts allele were grown at 33°C, and all other strains at 30°C.

### Transformations

ORC1-mNeonGreen-3xFLAG, CDC6-mNeonGreen-3xFLAG, and MCM4-mScarletI-3xFLAG strains were generated by introducing transgenes into the corresponding temperature-sensitive mutants (*orc1-1*, *cdc6-1*, *mcm4-1* (Tulin and Cross, 2014; Breker et al., 2018)). The MCM4-Venus strain was generated similarly in Ikui *et al*. 2021 (Ikui et al., 2021). All other gene fusions were made by Cas9-mediated insertion of the mNeonGreen-3xFLAG or mScarletI-3xFLAG cassette at the C-terminus of the endogenous gene in wild type cells.

For transgene integration, linearized plasmids containing the gene fusions were introduced by electroporation using a GenePulser XCell (BioRad) set to 500 V voltage, 50 µF capacitance, and 800 Ω resistance. Transformants were selected on TAP plates at 33°C for rescue of the ts phenotype, and screened by PCR and western blotting for integration and expression of the gene fusion. Complete rescue of temperature sensitivity was confirmed by serial dilution plating assays.

For endogenous gene tagging, PCR amplicons containing a gene fragment (from the predicted Cas9 cut site to before the stop codon) fused to mNeonGreen-3xFLAG or -mScarletI-3xFLAG and either a hygromycin or paromomycin resistance cassette, and pre-conjugated Cas9-sgRNA complexes (Cas9 - IDT Cat. No. 1081058) were simultaneously introduced by electroporation using a Neon NxT Electroporation System (Invitrogen) set to 2500 V voltage, 12 ms pulse width, and 2 pulses, using 10 µl tips (ThermoFisher Cat. No. N1096). For ORC2 and ORC6 tagging, two amplicons were introduced simultaneously; one containing a hygromycin resistance cassette, the other containing the gene fragment and tag. The electroporation buffer was TAP-sucrose 40mM with three times the normal concentration of salts (21 mM NH_4_Cl, 1.2 mM MgSO_4_, 1.0 mM CaCl_2_), which greatly improved electroporation success compared to normal TAP-sucrose. Transformants were selected on TAP plates supplemented with either 10 µg/µl hygromycin or 7.5-10 µg/µl paromomycin, and screened either by PCR and western blotting or by fluorescence microscopy.

Transformants were backcrossed once to the wild type before analysis or further crosses. Gene fusions were combined with one another and with ts alleles by mating and tetrad analysis.

### Live cell imaging

Images were acquired using an Eclipse Ti2 microscope (Nikon) and an ORCA-FusionBT sCMOS camera (Hamamatsu). The light source for fluorescence images was a SOLA Light Engine (Lumencor). The YFP (excitation 488-512 nm, emission 528-556 nm), Cy3 (excitation 542-566 nm, emission 582-636 nm), and mCherry (excitation 542-582 nm, emission 603-679 nm) High Signal-to-Noise BL Series Large FOV filter cubes from Nikon were used to image mNeonGreen/Venus, mScarletI, and chlorophyll background, respectively. Cells were imaged at a single plane of focus for timelapse imaging, and at 11 planes 0.5 μm apart for ORC1 nuclear export timecourses. Deconvolution of autofluorescence signal was done as described by Pecani *et al*. (2022). All fluorescence images presented are post-deconvolution.

To prepare cells for division cycle imaging, cells were synchronized and released into G1 as described above, and collected 9-10 hours post refeeding. Cells were pipetted onto an agar slab (0.5% agar TAP), which was placed in a glass bottom dish (MatTek Cat. No. P35G-1.5-20). A 1.5 mm glass coverslip was placed on top of the agar slab. Temperature was maintained on the microscope using an STX Stage Top Incubator (Tokai Hit) set to either 30°C or 33.5°C, with the moat filled with water.

### Chromatin immunoprecipitation and sequencing

Cells were collected 14 hours after release into G1, resuspended in KH buffer (20 mM Hepes-KOH pH 7.6, 80 mM KCl), then mixed with an equal volume 0.7% formaldehyde in KH buffer. After 10 minutes on a rocker at room temperature, 1/20 volume 2.5 M glycine was added and cells were placed back on the rocker for 5 minutes (Fixation conditions were from Strenkert *et al*. (2011). Fixed cells were washed in PBS, resuspended in lysis buffer (50 mM Tris pH 7.5, 150 mM NaCl, 1.5 mM EDTA, 0.5% Sarkosyl, 0.1% DOC, 0.5% Triton-X 100, cOmplete EDTA-free protease inhibitor (Roche)), and lysed with glass beads (Sigma Cat. No. G8772) using a FastPrep-24 (MP Biomedicals) set to 5 m/s for 60 sec twice. Lysates were collected by centrifugation and sonicated using an S2 Ultrasonicator (Covaris) at 4°C for 8 minutes, with settings of duty factor 5%, intensity 3, cycles/burst 100. Sonicated lysates were cleared by centrifugation twice then incubated with protein G dynabeads (Invitrogen) to reduce non-specific binding during immunoprecipitation. Protein G Dynabeads pre-complexed with anti-FLAG M2 antibody (Sigma Cat. No. F1804) were added and samples were incubated overnight at 4°C with rotation. Beads were washed 3 times with a wash buffer (50 mM Tris pH 8.0, 1 mM EDTA, 1% NP-40, 0.1% SDS, 0.5% DOC) containing 150 mM NaCl, 300 mM NaCl, and 250 mM LiCl, sequentially, then twice with Tris-EDTA buffer. Proteins were eluted in 1% SDS Tris-EDTA buffer at 65°C twice. Samples were treated with RNAse A, then proteinase K for 4 hours at 65°C to reverse cross-linking. DNA was purified using a NucleoSpin Gel and PCR Clean-up kit (Machery-Nagel). ChIP protocol was adapted from Zhu *et al*. (2025). Library preparation and sequencing (2×150 bp paired-end) were performed by the Epigenetics Resource Center at the CUNY Advanced Science Research Center.

Trimmed reads were mapped to the *Chlamydomonas reinhardtii* reference genome v6.0 (Craig et al., 2023) using Bowtie2 (Langmead and Salzberg, 2012), then filtered. Local enrichment relative to input samples was calculated using the deepTools (Ramírez et al., 2014) tool bamCompare. Peaks calling was done using MACS2 (Zhang et al., 2008).

### Co-immunoprecipitation and mass spectrometry

Cells were collected 13 hours after release into G1, resuspended in IP buffer (40 mM HEPES-Na pH 7.5, 1 mM EDTA, 1% Triton-X 100, 150 mM NaCl, cOmplete EDTA-free protease inhibitor (Roche)), and lysed with glass beads using a FastPrep-24 (MP Biomedicals). Lysates were collected and cleared by centrifugation, and M-270 Epoxy Dynabeads (ThermoFisher Cat. No. 14302D) conjugated with anti-FLAG M2 antibody (Sigma Cat. No. F1804) were added. After 1 hour incubation at 4°C, beads were washed 3 times with IP buffer, then 3 times with IP buffer without Triton-X 100. Proteins were eluted at 70°C in 1.1x SDS buffer (69 mM Tris-HCl pH 6.8, 11% glycerol, 2.3% SDS, 0.0028% Bromophenol Blue) for 10 minutes, then 1/10 volume 20% β-mercaptoethanol was added and samples were again incubated at 70°C for 10 minutes. Mass spectrometry and data processing were performed by the Rockefeller University Proteomics Resource Center.

### SDS-PAGE and Immunoblotting

To prepare samples for acrylamide gel electrophoresis, cells were lysed in RIPA buffer (50 mM Tris pH 7.4, 0.1% SDS, 0.5% DOC, 1% NP-40, 150 mM NaCl, cOmplete EDTA-free protease inhibitor (Roche)) with glass beads using a FastPrep-24 (MP Biomedicals). Lysates were cleared by centrifugation, and aliquots were mixed with equal volumes of 2x Laemmli buffer (125 mM Tris-HCl pH 6.8, 20% glycerol, 4.2% SDS, 0.005% Bromophenol Blue) and heated at 90-95°C for 3-5 minutes. After gel electrophoresis and western blotting, immunostaining was done using anti-FLAG M2 (HRP-conjugated, Sigma Cat. No. A8592) or anti-Atpβ (Agrisera Cat. No. AS05) as the primary antibody, and HRP-conjugated anti-rabbit IgG (Cytiva Cat. No. NA934) as the secondary antibody for Atpβ. HRP was detected using SuperSignal West Pico PLUS Chemiluminescent Substrate (ThermoFisher Cat. No. 34577) and an Amersham Imager 680 (GE). Protein phosphorylation was analyzed using 7.5% acrylamide Superep Phos-tag gels (Fujifilm Wako Pure Chemical Corporation).

### Flow cytometry

Samples were prepared as in Ikui *et al* (Ikui et al., 2021). Cells were fixed with chilled 3:1 mixtures of ethanol and acetic acid and left at −20°C for at least 2 hours, then washed and resuspended in PBS, and treated with RNase A. Cells were then resuspended in 500 nM Sytox Green in PBS to stain DNA. Samples were analyzed using an Accuri C6 (BD Biosciences).

## Supplemental material

Fig. S1 shows pre-RC components across complete division cycles.

Fig. S2 shows cell cycle profiles of cells used for AP-MS and additional annotations of mass spec data.

Fig. S3 shows PCNA across a complete division cycle, and durations of S and G2 phases measured by PCNA foci.

Fig. S4 shows cell cycle profiles of cells used for the ORC1 localization timecourse in Fig. 4C.

Fig. S5 shows phosphorylation analyses of ORC1. Videos S1-9 show example cells either completing division cycles or entering cell cycle arrest, related to the main figures. Table S1 lists all strains used to generate the included data.

## Acknowledgments

We thank Masayuki Onishi for plasmids and for general advice, and Frederick Cross for mutants and general advice. We thank Masato Kanemaki for advice with ChIP-Seq, and Michael Rout for the suggestion that partial NPC disassembly may occur in *Chlamydomonas*. This work was supported by NIH grant SC1GM121242 and NSF grant 2448323 to A.E.I. G.S.D. was supported by a dissertation year fellowship from the CUNY Graduate Center.

## Data Availability

All data reported in this paper will be shared upon request to Amy E Ikui. Mass spectrometry data has been deposited in the PRIDE repository under accession number PXD086428. *Chlamydomonas* strains and plasmids generated in this study are also available upon request.

## Author contributions

G.S.D: conceptualization, data curation, formal analysis, investigation, methodology, resources, software, validation, visualization, writing – original draft, writing – review & editing. A.E.I.: conceptualization, funding acquisition, investigation, project administration, resources, supervision, writing – review & editing.

## Abbreviations

APC: Anaphase promoting complex
CDK: Cyclin dependent kinase
ChIP-Seq: Chromatin immunoprecipitation and sequencing
NE: Nuclear envelope
NGF: mNeonGreen-3xFLAG
NPC: Nuclear pore complex
ORC: Origin recognition complex
PCNA: Proliferating Cell Nuclear Antigen
pre-RC: Pre-replicative complex
TAP: Tris acetate phosphate
ts: Temperature sensitive

