## Supplemental Table 1 for "Spatial control of the origin recognition complex during multiple fission in *Chlamydomonas reinhardtii*"

| Strain | Relevant Genotype | Source | Figures | Note | Endogenous tag Gene ID |
|---|---|---|---|---|---|
| CC-4402 | Wild type | Dutcher S. | 5C, S5A, S5B, S5C | | |
| GD59-3C | *orc1-1*; ORC1:NGF-TG | This study | 1G, 3A, 4C, 5C, S2A, S2B, S4, S5A, S5B, S5C, S5D | *orc1-1* allele from Tulin & Cross 2014 | |
| GD77-6D | *orc1-1*; ORC1:NGF-TG; HTR1:ScF | This study | 1C, 1D, 1E, 2A | | Cre06.g276850 (HTR1) |
| GD182-10A | *orc1-1*; ORC1:NGF-TG; PCNA:ScF | This study | 1F, S1, Video S1 | | Cre12.g515850 (PCNA) |
| GD182-7C | *orc1-1*; ORC1:NGF-TG; PCNA:ScF | This study | 4A, 4B | | |
| GD96-4A | *orc1-1*; *cdka*::aphVII; ORC1:NGF-TG | This study | 4C, S4, S5A | *cdka::aphVII* allele from Atkins & Cross 2018 | |
| GD65-2D | *orc1-1*; *cdkb1-1*; ORC1:NGF-TG | This study | 4C, 5A, 5C, S4, S5A, Video S5 | *cdkb1-1* allele from Tulin & Cross 2014 | |
| GD57-1A | *orc1-1*; *cycb1-5*; ORC1:NGF-TG | This study | 4C, 5A, 5C, S4, S5A, Video S5 | *cycb1-5* allele from Breker *et al*. 2018 | |
| GD103-3B | *orc1-1*; *cdkb1-1*; *cdka*::aphVII; ORC:NGF-TG | This study | 4C, S4, S5A | | |
| GD98-3A | *orc1-1*; *cycb1-5*; *cdka*::aphVII; ORC1:NGF-TG | This study | 4C, S4, S5A | | |
| GD58-4F | *orc1-1*; *cdc27-6*; ORC1:NGF-TG | This study | 2B, 2C, 5B, 5C, Video S6 | *cdc27-6* allele from Breker *et al*. 2018 | |
| GD91-1D | *orc1-1*; *cdc20-1*; ORC1:NGF-TG | This study | 5B, 5C, Video S6 | *cdc20-1* allele from Breker *et al*. 2018 | |
| GD88-9D | *orc1-1*; *mcm4-1*; ORC1:NGF-TG; MCM4:ScF-TG | This study | 6A, 6B | *mcm4-1* allele from Breker *et al*. 2018 | |
| GD127-1D | *orc1-1*; ORC1:NGF-TG; NUP62:ScF | This study | 7D, 7E | | Cre16.g677700 (NUP62) |
| GD93-3C | *cdc6-1*; CDC6:NGF-TG; HTR1:ScF | This study | 1H, S1 | *cdc6-1* allele from Tulin & Cross 2014 | |
| GD94-4B | *cdc6-1*; *cdc27-6*; CDC6:NGF-TG | This study | 5D | | |
| GD90-2B | *cdc6-1*; *cdc20-1*; CDC6:NGF-TG | This study | 5D | | |
| GD102-3D | CDT1:NGF | This study | 1H, S1 | | Cre03.g163300 (CDT1) |
| GD106-3D | *cdc27-6*; CDT1:NGF | This study | 5D | | |
| GD107-2B | *cdc20-1*; CDT1:NGF | This study | 5D | | |
| AI61-17A | *mcm4-1*; MCM4:Venus-TG | Ikui *et al*. 2021 | 1H, S1 | | |
| AI59-17A | *mcm4-1*; *cdc27-6*; MCM4:Venus-TG | Ikui *et al*. 2021 | 5D | | |
| GD92-2C | *mcm4-1*; *cdc20-1*; MCM4:Venus-TG | This study | 5D | | |
| GD95-2B | *mcm4-1*; *rnr1-1*; MCM4:ScF-TG | This study | 2B, 2C | *rnr1-1* allele from Breker *et al*. 2018 | |
| GD140-1A | NLS-NGF-TG | This study | 3A, S2A, S2B | | |
| GD192-3A | ORC2:NGF | This study | 3B, 3C, 3D, S1, Video S2 | | Cre03.g199400 (ORC2) |
| GD195-2A | ORC6:NGF | This study | 3F, 3G, S1, Video S3 | | Cre06.g285650 (ORC6) |
| GD173-2A | PCNA:NGF | This study | S3A, S3B, S3C, Video S4 | | |
| GD128-1A | NUP133:NGF | This study | 7A | | Cre12.g521750 (NUP133) |
| GD134-11A | NUP133:NGF; NUP62:ScF | This study | Video S7 | | |
| GD178-1C | *cdkb1-1*; NUP133:NGF | This study | 7B, Video S8 | | |
| GD132-1B | *cdc27-6*; NUP133:NGF | This study | 7C, Video S9 | | |
| GD179-3C | *cdc20-1*; NUP133:NGF | This study | 7C, Video S9 | | |
| GD115-1D | NUP43:NGF | This study | 7A | | Cre02.g090600 (NUP43) |
| GD166-3B | NUP155:NGF | This study | 7A | | Cre09.g394350 (NUP155) |
| GD150-1A | NUP93:NGF | This study | 7A | | Cre17.g717800 (NUP93) |
| GD118-2B | NUP62:NGF | This study | 7A | | |
| GD180-2A | *cdkb1-1*; NUP62:NGF | This study | 7B, Video S8 | | |
| GD123-4D | *cdc27-6*; NUP62:NGF | This study | 7C, Video S9 | | |
| GD181-1B | *cdc20-1*; NUP62:NGF | This study | 7C, Video S9 | | |

TG=transgene
NGF-mNeonGreen-3xFLAG
Scf=mScarlet-3xFLAG
