## Supplemental Figures for "Spatial control of the origin recognition complex during multiple fission in *Chlamydomonas reinhardtii*"

Fig. S1

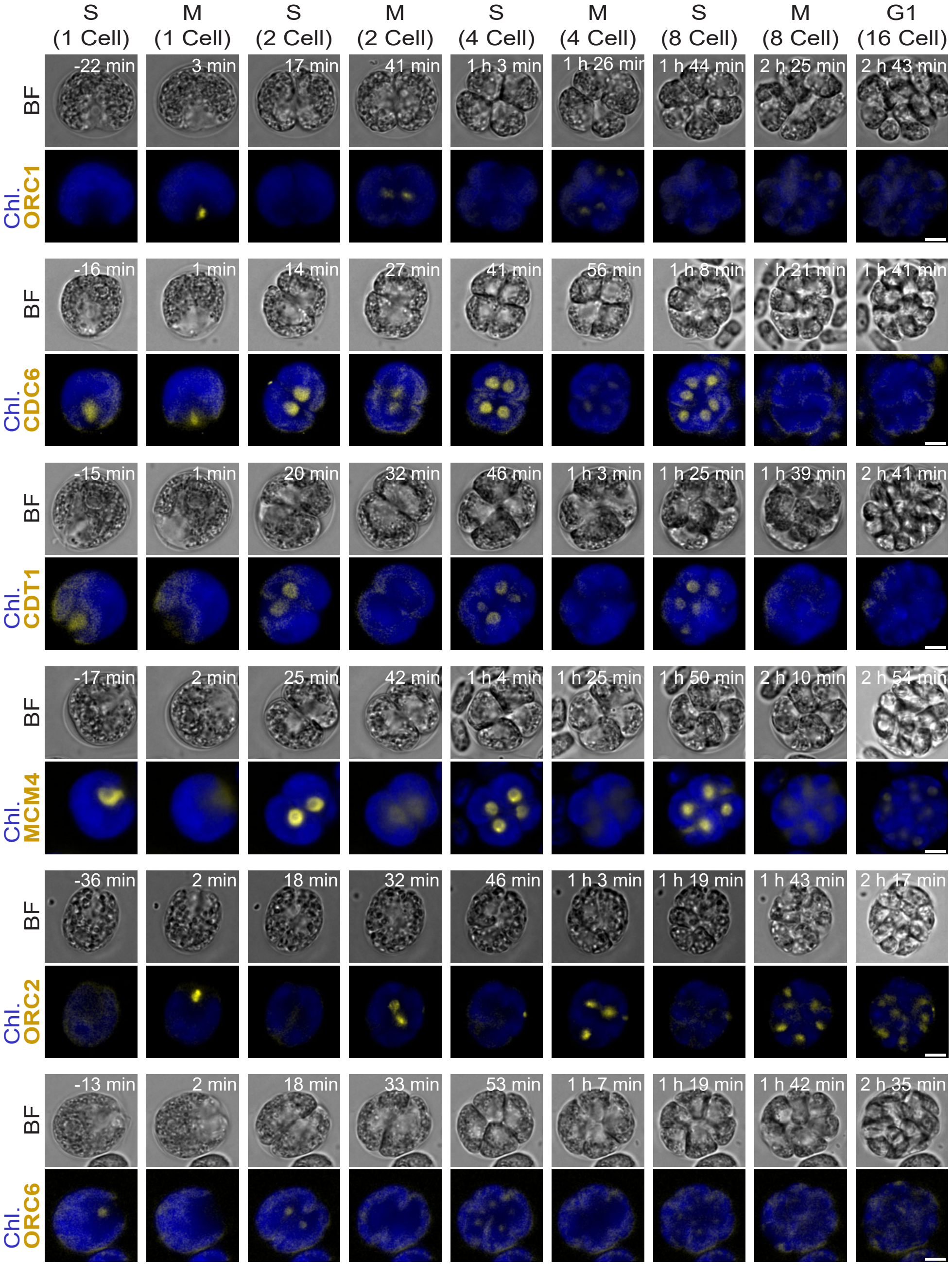

S (1 Cell)
M (1 Cell)
S (2 Cell)
M (2 Cell)
S (4 Cell)
M (4 Cell)
S (8 Cell)
M (8 Cell)
G1 (16 Cell)
BF
-22 min
3 min
17 min
41 min
1 h 3 min
1 h 26 min
1 h 44 min
2 h 25 min
2 h 43 min
Chl. ORC1
BF
-16 min
1 min
14 min
27 min
41 min
56 min
1 h 8 min
` h 21 min
1 h 41 min
Chl. CDC6
BF
-15 min
1 min
20 min
32 min
46 min
1 h 3 min
1 h 25 min
1 h 39 min
2 h 41 min
Chl. CDT1
BF
-17 min
2 min
25 min
42 min
1 h 4 min
1 h 25 min
1 h 50 min
2 h 10 min
2 h 54 min
Chl. MCM4
BF
-36 min
2 min
18 min
32 min
46 min
1 h 3 min
1 h 19 min
1 h 43 min
2 h 17 min
Chl. ORC2
BF
-13 min
2 min
18 min
33 min
53 min
1 h 7 min
1 h 19 min
1 h 42 min
2 h 35 min
Chl. ORC6

**Figure S1. Pre-replicative complex component localizations across successive S and M phases.**

ORC1-mNeonGreen-3xFLAG (ORC1-NGF), CDC6-NGF, CDT1-NGF, MCM4-Venus, ORC2-NGF, or ORC6-NGF across four rounds of division. Autofluorescence background (blue) is overlaid onto the mNeonGreen channel (yellow). t0 = first mitotic entry marked by nucleolus dissipation. Scale bars 5 µm.

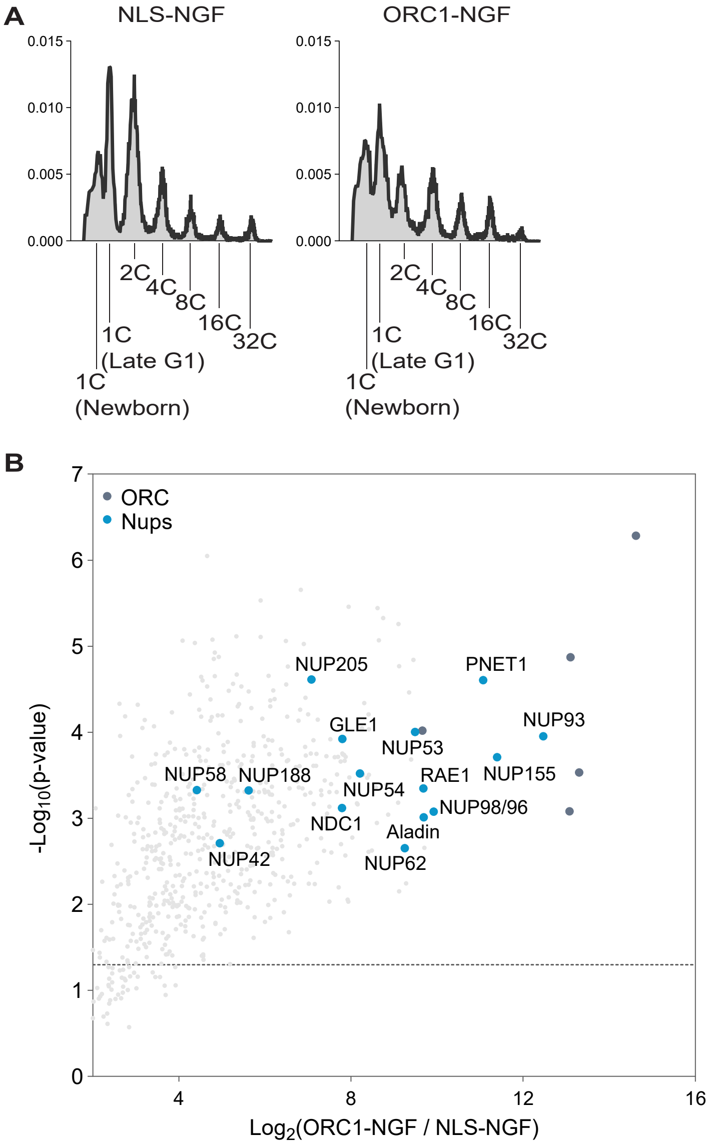


A
NLS-NGF
0.015
0.010
0.005
0.000
1C (Newborn)
1C (Late G1)
2C
4C
8C
16C
32C
ORC1-NGF
0.015
0.010
0.005
0.000
1C (Newborn)
1C (Late G1)
2C
4C
8C
16C
32C
B
ORC
Nups
-$Log_{10}$(p-value)
7
6
5
4
3
2
1
0
NUP205
PNET1
GLE1
NUP93
NUP53
NUP58
NUP188
NUP54
RAE1
NUP155
NDC1
NUP98/96
Aladin
NUP42
NUP62
4
8
12
16
$Log_{2}$(ORC1-NGF / NLS-NGF)

**Figure S2. Additional data for ORC1 affinity purification mass spectrometry.**

**(A)** DNA content of cells used for NLS-NGF (control) and ORC1-NGF affinity purification, measured by flow cytometry (x-axis: fluorescence intensity, y-axis: frequency). Data are from one biological replicate each. **(B)** NPC components identified by mass spectrometry analysis of affinity purified samples using ORC1-NGF as bait in dividing cells. As in Fig. 3A. NPC components highlighted in blue, ORC subunits in grey.

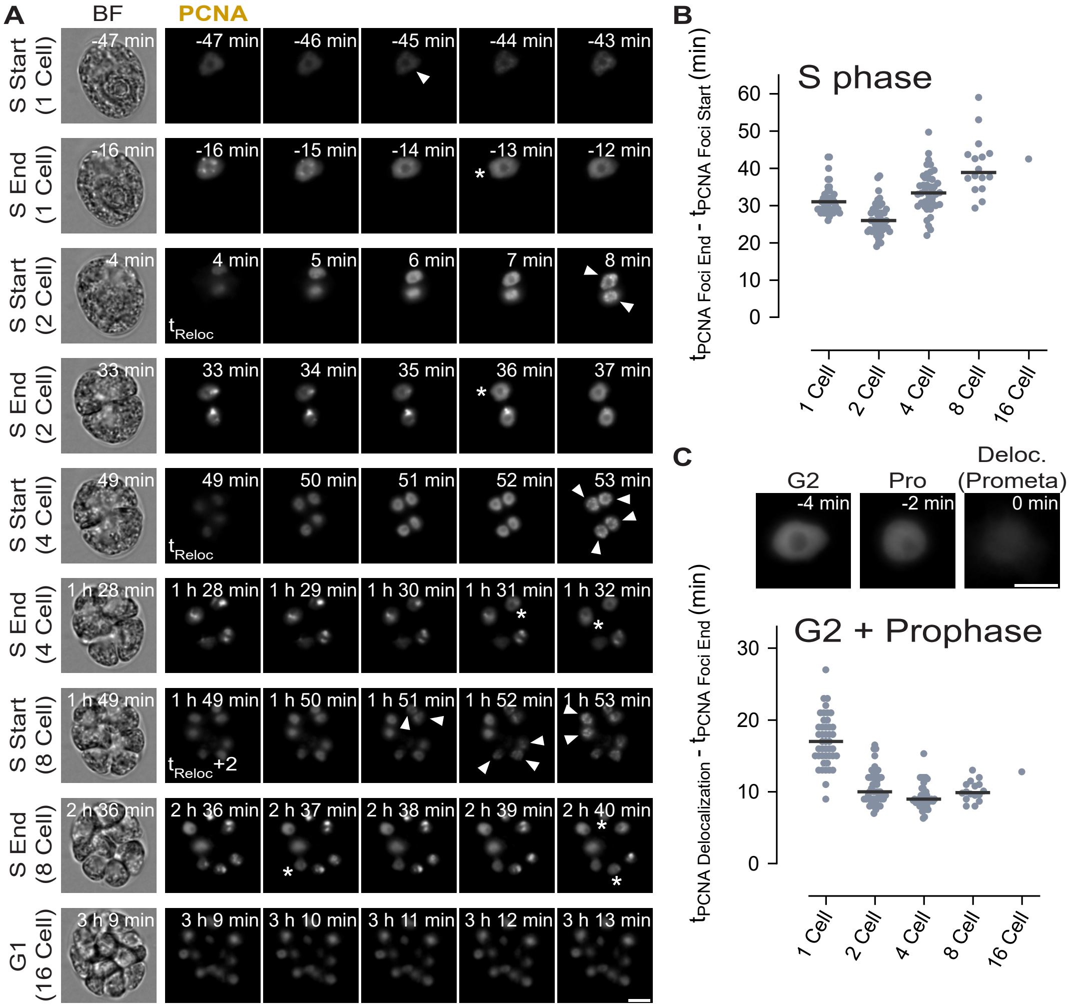

A
BF
PCNA
S Start (1 Cell)
-47 min
-47 min
-46 min
-45 min
-44 min
-43 min
S End (1 Cell)
-16 min
-16 min
-15 min
-14 min
-13 min
*
-12 min
S Start (2 Cell)
4 min
4 min
$t_{Reloc}$
5 min
6 min
7 min
8 min
S End (2 Cell)
33 min
33 min
34 min
35 min
36 min
*
37 min
S Start (4 Cell)
49 min
49 min
$t_{Reloc}$
50 min
51 min
52 min
53 min
S End (4 Cell)
1 h 28 min
1 h 28 min
1 h 29 min
1 h 30 min
1 h 31 min
*
1 h 32 min
*
S Start (8 Cell)
1 h 49 min
1 h 49 min
$t_{Reloc}+2$
1 h 50 min
1 h 51 min
1 h 52 min
1 h 53 min
S End (8 Cell)
2 h 36 min
2 h 36 min
2 h 37 min
*
2 h 38 min
2 h 39 min
2 h 40 min
*
*
G1 (16 Cell)
3 h 9 min
3 h 9 min
3 h 10 min
3 h 11 min
3 h 12 min
3 h 13 min
B
S phase
$t_{PCNA\ Foci\ End} - t_{PCNA\ Foci\ Start}$ (min)
60
50
40
30
20
10
0
1 Cell
2 Cell
4 Cell
8 Cell
16 Cell
C
G2
-4 min
Pro
-2 min
Deloc. (Prometa)
0 min
G2 + Prophase
$t_{PCNA\ Delocalization} - t_{PCNA\ Foci\ End}$ (min)
30
20
10
0
1 Cell
2 Cell
4 Cell
8 Cell
16 Cell

**Figure S3. PCNA foci during multiple fission.**

**(A)** PCNA-mNeongreen-3xFLAG (PCNA-NGF) across four rounds of division. Timepoints shown correspond to appearance (S start) or disappearance (S end) of PCNA-NGF foci preceding each division. White arrows: foci appearance events. Asterisks: foci disappearance events. ‘$t_{Reloc}$’ is the timepoint of PCNA-NGF relocalization to daughter nuclei, i.e. the end of mitosis. t0 = first mitotic entry marked by nucleolus dissipation. Scale bar 5 µm. **(B)** Durations of S phase. Relative timings of PCNA-NGF foci appearance and disappearance from a single round of imaging, manually scored. n = 44 total (2-division cells: 2, 3-division: 26, 4-division: 15, 5-division: 1). **(C)** Durations of G2. Top: Example images of mitotic PCNA-NGF delocalization and preceding timepoints. From same cell as in A. Scale bar 5 µm. Bottom: Relative timings of PCNA-NGF foci disappearance and PCNA-NGF delocalization, a marker of mitotic entry. From same cells as in B.

Fig. S4

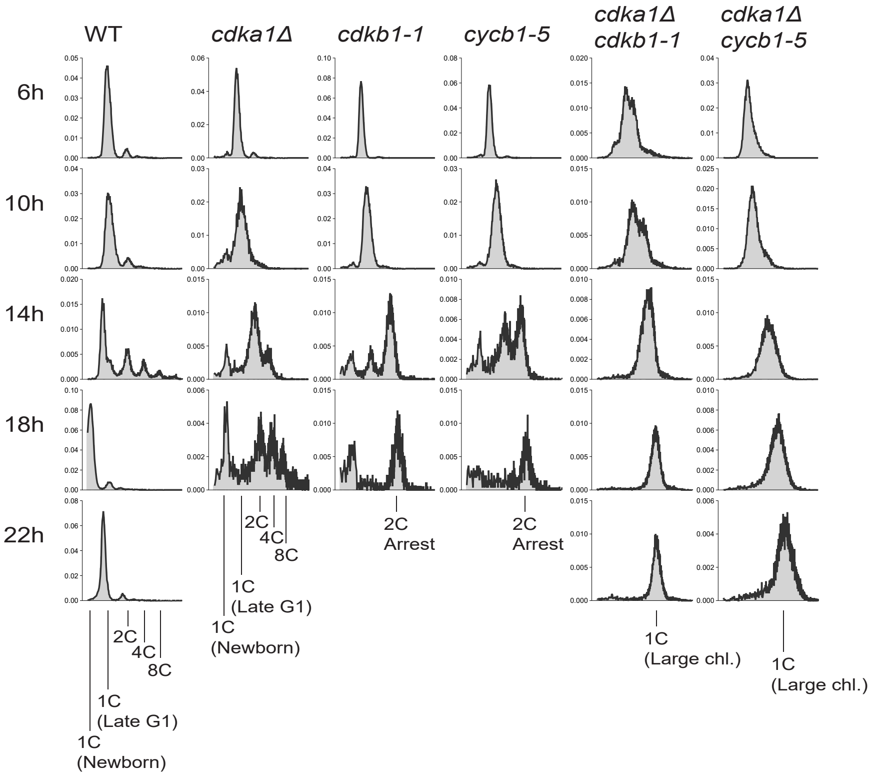

WT
cdka1Δ
cdkb1-1
cycb1-5
cdka1Δ cdkb1-1
cdka1Δ cycb1-5
6h
0.05 0.04 0.03 0.02 0.01 0.00
0.06 0.04 0.02 0.00
0.10 0.08 0.06 0.04 0.02 0.00
0.08 0.06 0.04 0.02 0.00
0.020 0.015 0.010 0.005 0.000
0.04 0.03 0.02 0.01 0.00
10h
0.04 0.03 0.02 0.01 0.00
0.03 0.02 0.01 0.00
0.04 0.03 0.02 0.01 0.00
0.03 0.02 0.01 0.00
0.015 0.010 0.005 0.000
0.025 0.020 0.015 0.010 0.005 0.000
14h
0.020 0.015 0.010 0.005 0.000
0.015 0.010 0.005 0.000
0.015 0.010 0.005 0.000
0.010 0.008 0.006 0.004 0.002 0.000
0.010 0.008 0.006 0.004 0.002 0.000
0.015 0.010 0.005 0.000
18h
0.10 0.08 0.06 0.04 0.02 0.00
0.006 0.004 0.002 0.000
0.015 0.010 0.005 0.000
0.015 0.010 0.005 0.000
0.015 0.010 0.005 0.000
0.010 0.008 0.006 0.004 0.002 0.000
22h
0.08 0.06 0.04 0.02 0.00
0.015 0.010 0.005 0.000
0.006 0.004 0.002 0.000
2C
4C
8C
1C (Late G1)
1C (Newborn)
2C
4C
8C
1C (Late G1)
1C (Newborn)
2C Arrest
2C Arrest
1C (Large chl.)
1C (Large chl.)

**Figure S4. Cell cycle profile of ORC1 localization timecourse samples**

DNA content of cells in Fig. 4C, measured by flow cytometry (x-axis: fluorescence intensity, y-axis: frequency). Lack of DNA replication in *cdka1*Δ *cdkb1-1* and *cdka1*Δ *cycb1-5* double mutants is evidenced by maintenance of a single peak. Increasing DNA content as cells grow (‘Large chl.’ in figure) is a known phenomenon likely caused by chloroplast DNA replication.

Fig. S5

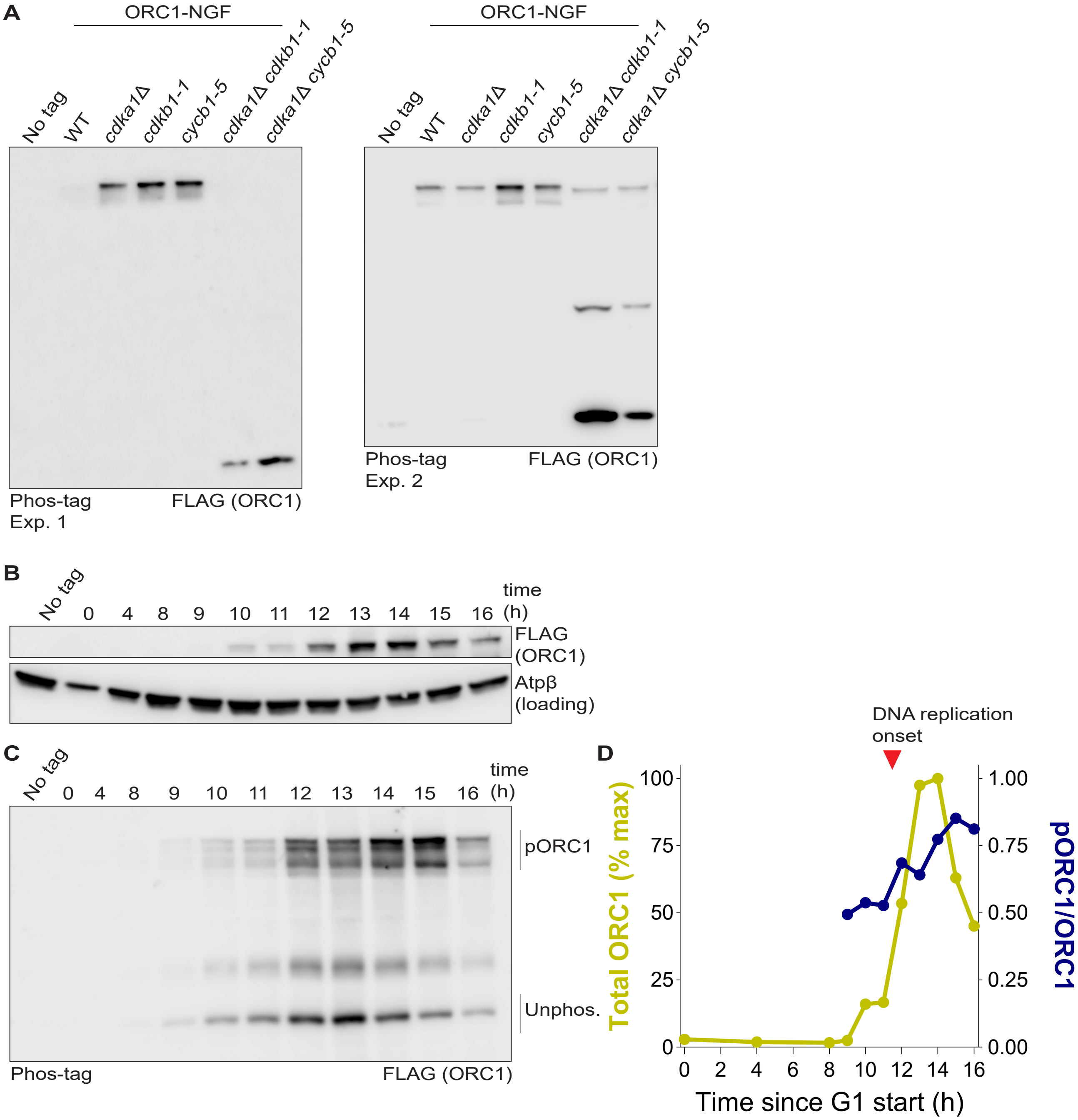

A
ORC1-NGF
No tag
WT
cdka1Δ
cdkb1-1
cycb1-5
cdka1Δ cdkb1-1
cdka1Δ cycb1-5
Phos-tag
Exp. 1
FLAG (ORC1)
ORC1-NGF
No tag
WT
cdka1Δ
cdkb1-1
cycb1-5
cdka1Δ cdkb1-1
cdka1Δ cycb1-5
Phos-tag
Exp. 2
FLAG (ORC1)
B
No tag 0 4 8 9 10 11 12 13 14 15 16 time (h)
FLAG (ORC1)
Atpβ (loading)
C
No tag 0 4 8 9 10 11 12 13 14 15 16 time (h)
pORC1
Unphos.
Phos-tag
FLAG (ORC1)
D
DNA replication onset
Total ORC1 (% max)
100
75
50
25
0
pORC1/ORC1
1.00
0.75
0.50
0.25
0.00
0 2 4 6 8 10 12 14 16
Time since G1 start (h)

**Figure S5. ORC1 phosphorylation analysis**

**(A)** Phos-tag gel ORC1-NGF immunoblots using cell cycle ts mutants. Anti-FLAG blots from two separate experiments shown. Cells were collected 14 hours after release into G1 at the restrictive temperature (33°C). **(B)** Timecourse ORC1-NGF immunoblot using regular SDS-PAGE. Cells were collected at the indicated timepoints after release into G1 at the restrictive temperature (33°C). **(C)** ORC1-NFG Phos-tag immunoblot using the same timecourse samples as in B. **(D)** Quantification of band intensities from ORC1-NGF immunoblots in B (Total ORC1) and C (pORC1/ORC1). pORC1/ORC1 calculated as the ratio of upper (pORC1 in C) and lowermost (Unphos. In C) bands. Red arrow indicates transition from mostly 1C to mostly >1C DNA content in flow cytometry data from the same samples used for gel electrophoresis.

**Video S1**. ORC1-mNeonGreen-3xFLAG across four divisions. Left: Brightfield. Right: Chlorophyll (blue) and mNeonGreen (yellow) fluorescence. Scale bar 5 µm.

**Video S2**. ORC2-mNeonGreen-3xFLAG across four divisions. Left: Brightfield. Right: Chlorophyll (blue) and mNeonGreen (yellow) fluorescence. Scale bar 5 µm.

**Video S3**. ORC6-mNeonGreen-3xFLAG across four divisions. Left: Brightfield. Right: Chlorophyll (blue) and mNeonGreen (yellow) fluorescence. Scale bar 5 µm.

**Video S4**. PCNA-mNeonGreen-3xFLAG across four divisions. Left: Brightfield. Right: Chlorophyll (blue) and mNeonGreen (yellow) fluorescence. Scale bar 5 µm.

**Video S5**. ORC1-mNeonGreen-3xFLAG (ORC1-NGF) in a *cdkb1-1* (top) or *cycb1-5* (bottom) cell entering cell cycle arrest at the restrictive temperature (33°C). Nucleolar ORC1-NGF is visible at start of videos. Left: Brightfield. Right: Chlorophyll (blue) and mNeonGreen (yellow) fluorescence. Scale bars 5 µm.

**Video S6**. ORC1-mNeonGreen-3xFLAG in a *cdc27-6* (top) or *cdc20-1* (bottom) cell entering metaphase arrest at the restrictive temperature (33°C). Left: Brightfield. Right: Chlorophyll (blue) and mNeonGreen (yellow) fluorescence. Scale bars 5 µm.

**Video S7**. NUP133-mNeonGreen-3xFLAG and NUP62-mScarletI-3xFLAG across four divisions. Leftmost: Brightfield. Rightmost: Chlorophyll (blue), mNeonGreen (yellow), and mScarletI (Red) fluorescence. Middle: Chlorophyll and either mNeonGreen or mScarletI. Scale bar 5 µm.

**Video S8**. NUP133-mNeonGreen-3xFLAG (top) or NUP62-mNeonGreen-3xFLAG (bottom) in *cdkb1-1* cells entering cell cycle arrest at the restrictive temperature (33°C). Left: Brightfield. Right: Chlorophyll (blue) and mNeonGreen (yellow) fluorescence. Scale bars 5 µm.

**Video S9**. NUP133-mNeonGreen-3xFLAG (top) or NUP62-mNeonGreen-3xFLAG (bottom) in *cdc27-6* (left) or *cdc20-1* (right) cells entering metaphase arrest at the restrictive temperature (33°C). Panel lefts: Brightfield. Rights: Chlorophyll (blue) and mNeonGreen (yellow) fluorescence. Scale bars 5 µm.

**Table S1**. Strains used in this study.
